# The annotated chromosome-level genome assembly of the water nymph worm *Pristina leidyi* (Annelida: Clitellata: Naididae), a model species for regeneration and asexual reproduction

**DOI:** 10.64898/2026.12.03.771182

**Authors:** Katerina Achilleos, Patricia Álvarez-Campos, Marc A. Bailie, Eduardo E. Zattara, Helena Garcia-Castro, Jordi Solana, B. Duygu Özpolat, Nathan J. Kenny

**Author notes:** Authors for Correspondence*: B. Duygu Özpolat, Eugene Bell Center for Regenerative Biology and Tissue Engineering, Marine Biological Laboratory, Woods Hole, MA, 02543, USA. Department of Biology, Washington University in Saint Louis, Saint Louis, MO, 63139, USA. Nathan J. Kenny, Department of Biochemistry, University of Otago, P.O. Box 56, Dunedin 9054, New Zealand. Co-first authors (Katerina Achilleos, Patricia Álvarez-Campos).

## Abstract

Clitellates, comprising a third of annelid diversity, inhabit freshwater and terrestrial habitats worldwide. Recent comparative macrosynteny studies have revealed that this lineage lost the conserved bilaterian structure shared by other annelids and show accelerated genome rearrangement. Genomic data from Naididae, a large family sister to other clitellates, is still largely lacking from the published record, but would allow further study of these changes. Within Naididae, which shows remarkable diversity of developmental capabilities and life-history strategies, *Pristina leidyi* (Pristininae) has been extensively studied for many aspects of its biology. Here, we present the first genome assembly of *P. leidyi*, a resource for developmental, evolutionary and functional genomic research in clitellates. The genome was assembled using PacBio long reads and Hi-C scaffolding, resulting in a 643.3 Mb assembly, including 21 chromosome-scale scaffolds, with an N50 of 27.5 Mb. Repetitive elements account for 38.14% of the genome, and 28,474 protein-coding genes are predicted. Assembly quality and gene content are broadly consistent with other annelid genomes, particularly clitellates. Gene family analysis reveals substantial turnover in *P. leidyi*, including expansions in families associated with cellular signalling, protein regulation, and cell–cell interactions. This high-quality genome provides a valuable resource for studies of annelid genome evolution, regeneration and asexual reproduction.

**Significance Statement:** Genomes of bilaterian animals tend to be conservative of structure and gene order, but this rule seems to be broken within Clitellata, the branch of Annelida that conquered freshwaters and land. However, we do not know when (and therefore, why) that change could have happened, since we lack sequenced genomes from any members of the Nadididae, the family sister to the lineage from which all other clitellate genomes have been sampled. The sequencing and chromosomal-level assembly of the genome of *Pristina leidyi*, a well-studied member of Naididae, provides a valuable resource, given that this family, besides its key phylogenetic position, is also known to harbour extraordinary diversity in regenerative and agametic reproduction abilities. The genome can be used along with existing transcriptional and experimental data to further research on annelid genomics, postembryonic development, and evolutionary biology

## Introduction

Annelids comprise over 20,000 species of marine, freshwater and terrestrial worms that play vital roles in all ecosystems they inhabit. Most lineages remained in marine habitats whereas Clitellata, colonized freshwater and terrestrial habitats (Erseus et al 2020). Clitellates represent over a third of annelid diversity, distributed in 27 families and 519 genera. Of the 230 annelid genomes available in NCBI, 72 belong to clitellates, 27 of them at chromosome level. Comparative macrosyntenic analyses revealed greater genome rearrangement in clitellates than in other annelid lineages, potentially involving genome atomization (chromosome fragmentation and reassembly) and associated with the transition to non-marine environments (Lewin et al. 2024; Vargas-Chavez 2025a). However, several important clitellate lineages remain unsampled, including Naididae, a large family of over 1,200 mostly freshwater species. Along with a handful of smaller families, Naididae is the sister group to all other clitellates (Figure 1A). It is currently unknown if their genomes share this clitellate loss of macrosynteny or retain ancestral organization.

**Fig 1.**
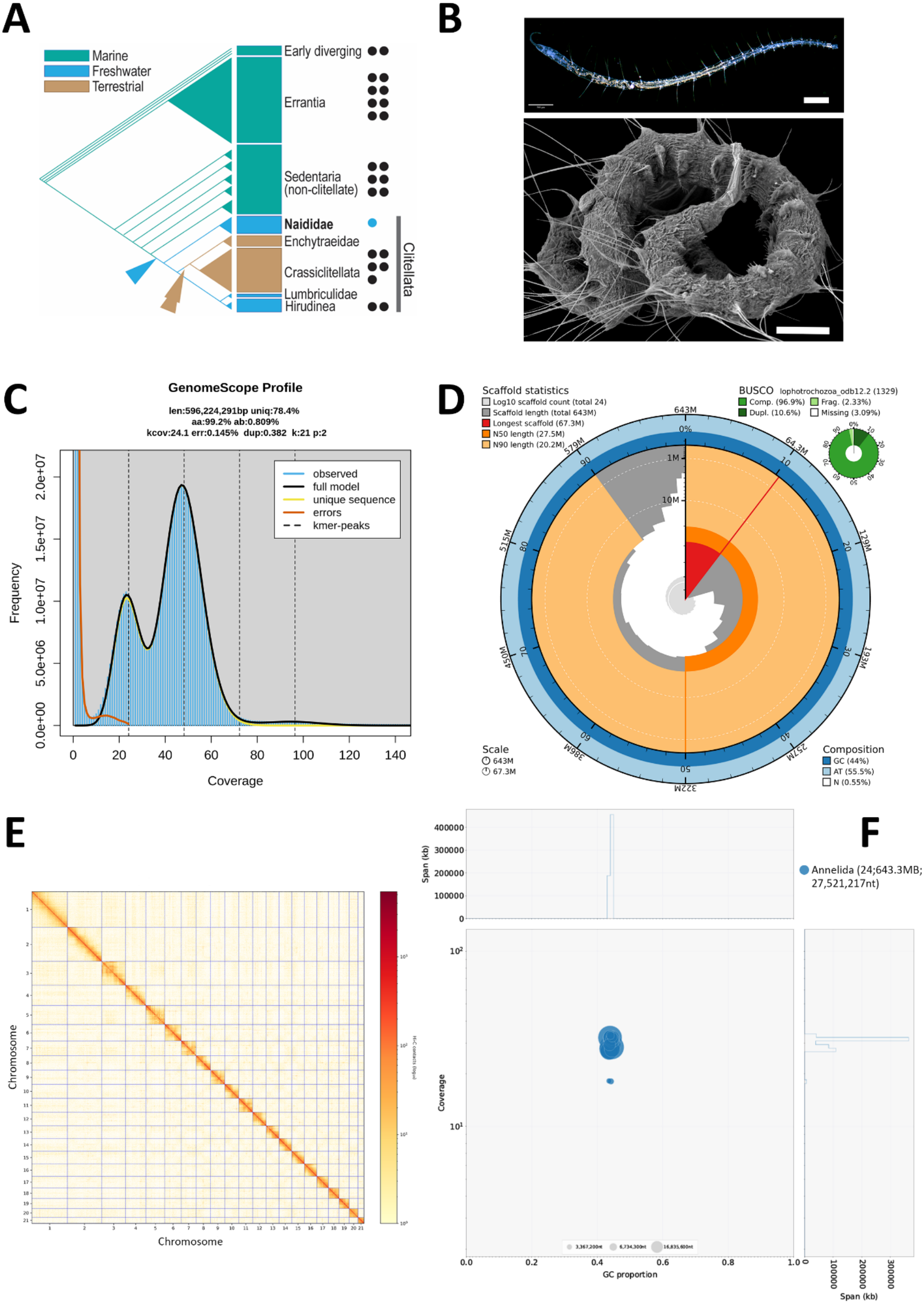
Genome assembly statistics for *P. leidyi*. **(A)** Phylogenetic relationships among main annelid groups and habitats. Rectangles are proportional to species richness and colour coded to most frequent habitat. Cladogram branches are colour-coded to represent inferred ancestral habitats; arrowheads point at habitat transitions (single blue: from marine to freshwater; double brown: freshwater to terrestrial). Black dots on the right represent number of chromosome-level genome assemblies within each group, as analyzed by Lewin et al 2024. The blue dot indicates the genome presented in this study. **(B)** *Pristina leidyi.* Scale bars, top: 500μm; bottom (100 μm). **(C)** GenomeScope2 profile of 21-mer frequencies in the *P. leidyi* genome. **(D)** Snailplot and BUSCO gene completeness assessment of the final assembly. **(E)** Hi-C contact map showing the chromosome-scale scaffolds. **(F)** Blobplot displaying the distribution of the *de novo* assembly by GC content and sequencing coverage.

Besides their key evolutionary position, Naididae shows an extraordinary diversity of developmental capabilities, with some lineages capable of extensive tissue and organ regeneration and asexual reproduction by agametic fission (Bely 2022 and references therein). Among them, the small freshwater species *Pristina leidyi* (Naididae: Pristininae; Figure 1B) has emerged as a key organism for comparative studies of regeneration, asexual reproduction and physiology, with many tools available including long-term live imaging (Zattara et al 2016). Its genome size has been estimated at ∼1.34 Gb using flow cytometry (Nyberg et al., 2012). Although transcriptomic studies (Nyberg et al., 2012; del Olmo et al., 2022), and a single-cell RNAseq cell atlas (Álvarez-Campos et al., 2024) have helped to resolve adult cell types and differentiation trajectories during regeneration and asexual reproduction, no genome-level resources are available. Here, we present the first genome assembly of *P. leidyi,* generated using PacBio long reads and Hi-C scaffolding.

## Results and Discussion

### Genome assembly and assessment

Sequencing generated 29.66 Gb of HiFi reads (read N50 = 12.6 kb) and 25.54 Gb of Omni-C reads (150 bp paired-end). *K*-mer analysis (*k* = 21) estimated a genome size of 596 Mb, with 0.8% heterozygosity and 21.6% repeat rates content (Figure 1C). The relatively low heterozygosity may reflect clonal reproduction, gene conversion, or the use of laboratory-maintained specimens derived from a single individual, although low heterozygosity is not uncommon within clitellates (Sherlock et al. 2025). The initial assembly comprised 360 contigs (660 Mb; N50= 11 Mb). Following error correction and long-read scaffolding, 307 scaffolds remained (N50= 12.7 Mb, 44.1% GC, and a maximum contig length 40.5 Mb). BUSCO analysis (Lophotrochozoa v12.2) recovered 96.8% complete, 2.33% fragmented, and 3.16% missing genes, statistics comparable to other clitellate genomes (Supplementary File 1, Figure S1.1).

Hi-C scaffolding resulted in 201 scaffolds (Supplementary File 1, Figure S1.2). Following removal of short contaminant sequences, 24 scaffolds remained, including 21 chromosome-scale scaffolds (Supplementary File 2). The final assembly spanned 643.3 Mb, (scaffold N50 = 27.5 Mb; longest scaffold 67.3 Mb, 44% GC). Reported clitellate chromosome numbers (N) range from 9 to 43, placing *P. leidyi* toward the middle of the expected range (Supplementary File 3). BUSCO analysis of the final assembly recovered 96.9% complete, 2.33% fragmented, and 3.09% missing lophotrochozoan genes (Figure 1D). The Hi-C contact map showed 21 distinct chromosome-scale interaction domains with strong intra-chromosomal contact enrichment and a continuous diagonal pattern with limited inter-chromosomal signal (Figure 1E). Taxonomic assignment showed that proteins from all 24 scaffolds are homologous to Annelida (Figure 1F).

### Genome content and functional annotation

Repetitive elements accounted for 38.14% of the genome, smaller than many annelids, whose genomes often present repeat contents exceeding 40% (Lewin et al. 2024). DNA transposons representing the largest proportion (19.41% of the genome), followed by LTR retrotransposons (6.44%), unclassified repeats (5.55%), and LINEs (3.01%) (Figure 2A, Supplementary File 4). The predominance of DNA transposons in *P. leidyi* is consistent with patterns reported in other clitellates (Supplementary File 3), although the relative abundance of individual transposon element (TE) classes varies among species. This is consistent with the proposed role of TE in genomic reshaping of this lineage (Vargas-Chávez et al. 2025a).

**Fig 2.**
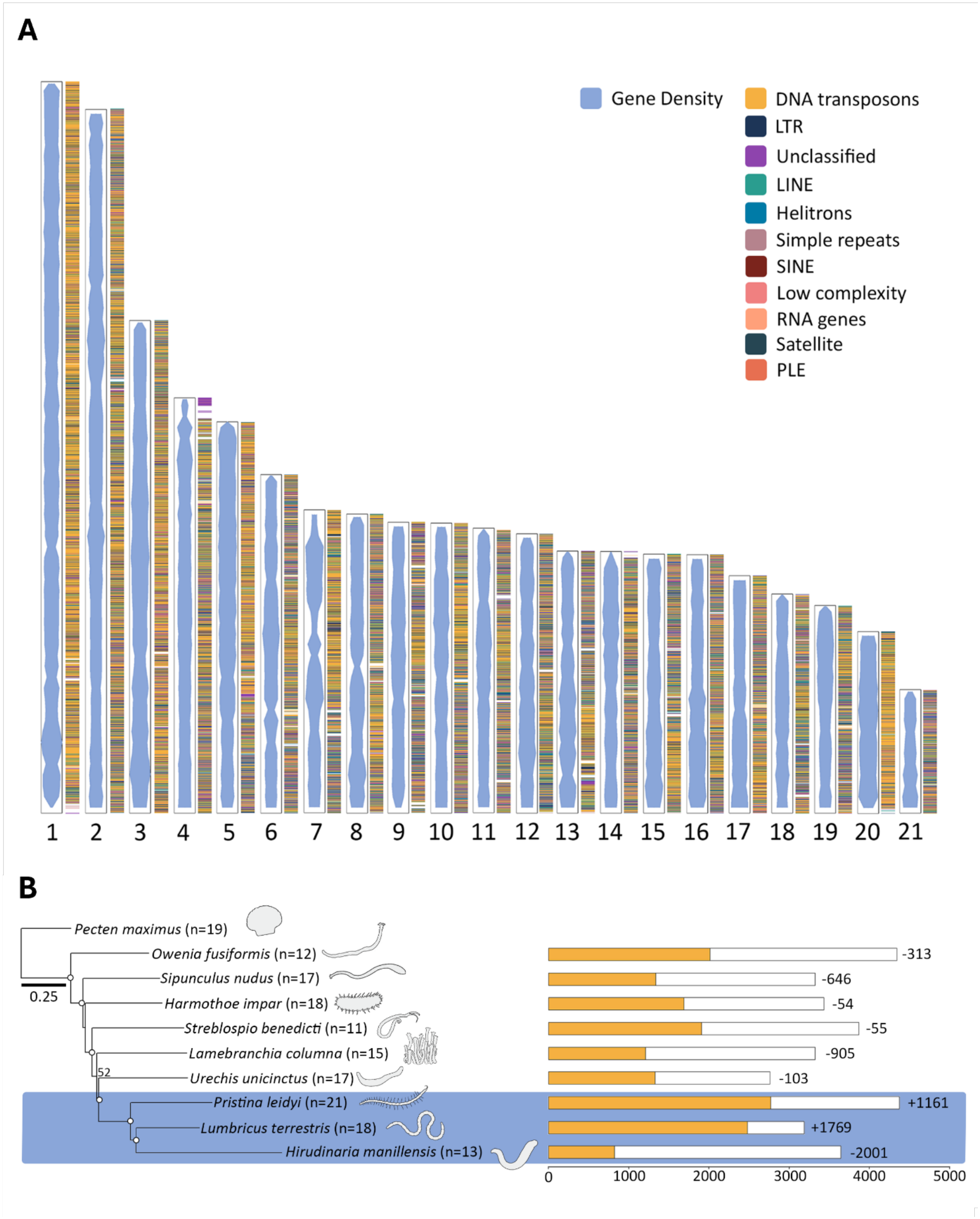
**(A)** RIdeogram of the 21 chromosome-length scaffolds of *Pristina leidyi* showing the genomic distribution of repeat classes (10kb windows) and gene density. **(B)** Species phylogeny (left) and gene family evolution inferred using CAFE (right). Open circles indicate 100% branch support. Numbers in parentheses denote chromosome numbers. Bars represent the numbers of expanded (orange) and contracted (white) gene families for each lineage, while the numbers adjacent to the bars indicate the net change in gene family number.

Genome annotation predicted 28,474 protein-coding genes, consistent with the total reported for other clitellates (Supplementary File 3). BUSCO analysis of the proteome recovered 95.3% complete, 1.7% fragmented, and 3% missing BUSCOs. Functional annotation assigned annotations to over 92% of predicted proteins (Supplementary File 5), with 72.57% receiving at least one Gene Ontology (GO) term.

### Gene family evolution in phylogenetic context

A phylogenomic analysis of protein sequences from eight chromosome-level annelid genomes and *P. leidyi* (Figure 2B) recovered a topology largely consistent with previous phylogenetic studies (e.g. Lewin et al. 2024). It supports the widely accepted division of Annelids into Errantia and Sedentaria, with *Owenia fusiformis* and *Sipunculus nudus* as sister taxa to other annelids. Within Sedentaria, clitellates form a distinct clade, with *P. leidyi* as sister to *Lumbricus terrestris* and *Hirudinaria manillensis*.

Gene family evolution inferred using CAFE5 revealed substantial variation in gene family turnover across annelid lineages (Figure 2B) with a rate of λ = 0.000785 (approximately 46% of the maximum possible λ for this topology, 0.001700). Most non-clitellate species displayed a net contraction in gene family number, with 54 to 905 gene families lost. Within Clitellata, *P. leidyi* exhibited one of the largest net expansions, with 1,161 gene families gained, second only to *L. terrestris* (+1,769). In contrast, *H. manillensis* showed the greatest net contraction among sampled species, with a loss of 2,001 gene families. The branch leading to *P. leidyi* was characterised by pronounced gene family expansion, with 2,766 expansion events and 1,605 contractions, resulting in a net gain of 1,161 families and an expansion to contraction ratio of 1.72. This high level of gene family turnover agrees with the dynamic gene family evolution reported across Clitellata, including extensive gene loss (Vargas-Chávez et al., 2025b; Wei et al., 2026).

Several gene families were expanded in *P. leidyi* relative to the other annelids analysed. Many of them have been implicated in regenerative processes across annelids and other invertebrates, including E3 ubiquitin-mediated protein regulation (del Olmo et al., 2022), CUB-domain proteins (Peiris et al., 2014), fibronectin-mediated cell signalling and Notch signalling (Bideau et al., 2026). Although these patterns do not establish a direct genetic basis for regeneration, the expansion of gene families involved in cell fate regulation, tissue organisation and remodelling is notable given the exceptional regenerative capacity of *P. leidyi*.

Conversely, *P. leidyi* exhibited significant contractions in gene families associated with lipid and steroid metabolism, digestion, postsynaptic membrane assembly and alpha/beta hydrolase domains. In particular, the contraction of families involved in steroid biosynthesis, glycerolipid metabolism, and fat digestion and absorption may reflect lineage-specific differences in nutritional ecology and physiological requirements. More broadly, changes in metabolic, stress-response and osmoregulatory functions have been repeatedly associated with adaptation to freshwater (Wei et al., 2026).

### Conclusion

We present the first chromosomal-level genome for *P. leidyi*. Repetitive and predicted protein-coding content are broadly comparable to those of other annelids, particularly clitellates. DNA transposable elements comprised a substantial proportion of the genome, consistent with the proposed role in genome restructuring in this lineage. Several expanded gene families are associated with cellular signalling and protein regulation, processes implicated in regeneration. Together, this genome provides a valuable resource for investigating the distinctive genome evolution and regenerative biology of clitellates.

## Material and Methods

### Sample collection and sequencing

High molecular weight (HMW) genomic DNA was extracted from a long-term clonal colony of *P. leidyi* maintained in the Özpolat lab, originally supplied by Alexa Bely, obtained from Carolina Biological Supply (Bely & Wray, 2001). Worms were cultured in sterile freshwater, starved for four days, washed 10 times with sterile freshwater and flash-frozen in liquid nitrogen. After washing in PBS, HMW DNA was isolated using a Monarch HMW DNA Extraction Kit following the manufacturer’s protocol and assessed for concentration and purity using Qubit spectrophotometry and a TapeStation genomic DNA assay. Sequencing was carried out by Cantata Bio. For construction of the PacBio library, genomic DNA was sheared into 20 kbp fragments using a Covaris G-tube and sequenced with the PacBio Sequel II platform. Dovetail Omni-C libraries were prepared following the company’s proprietary approach and sequenced on the HiSeq X platform to approximately 30× coverage.

### Genome assembly and assessment

PacBio QC was performed using NanoComp (De Coster & Rademakers, 2023) and NanoQC (De Coster et al. 2018). FastQC (Andrews 2010) was used for Omni-C data (Supplementary File 1, Figure S1.3). *K*-mer counting was performed using FastK (v1.1.0) (Myers 2020) and analyzed locally with GenomeScope (GeneScopeFK v1.0.0) (Ranallo-Benavidez et al. 2020) and Smudgeplot (v0.3.0) to estimate genome size and assess *k*-mer distributions (Supplementary File 1, Figure S1.4).

Genome assembly was performed using Hifiasm (v0.19.5, Cheng et al. 2021), in Hi-C integrated mode, incorporating both PacBio HiFi reads and Omni-C data, with redundant haplotigs removed by the default purging of Hifiasm. The draft assembly was polished through three iterative rounds of Racon (v1.5.0) (Vaser et al. 2017), using alignments generated by Minimap2 (v2.28) (Li 2018). Scaffolding with HiFi reads was then performed, two rounds of LongStitch (v1.0.5) (Coombe et al. 2021): Tigmint-long with ntLink, followed by Tigmint-long, ntLink and ARKS (LINKS v1.8.7) (Coombe et al. 2018). Genome quality was evaluated using QUAST v5.3.0 (Gurevich et al. 2013) and BUSCO v5.4.6 (Simão et al. 2015). Blobtools (Laetsch and Blaxter, 2017) together with DIAMOND (Buchfink et al. 2015) was used to run BLASTx searches for assignment of taxon identity against NCBI nr database (E value cutoff: 1e-5, best hit retained) to generate a snail plot (Supplementary File 1, Figure S1.1).

Chromosome-level scaffolding was performed using Omni-C data. Hi-C paired-end reads were independently aligned to the polished, scaffolded assembly using BWA-MEM v0.7.19 (Li 2013) with -5SP flags. Alignments processed with SAMtools v1.23 (Danecek et al. 2021) to add mate information and remove PCR/optical duplicates. Scaffolding was performed with YaHS v1.2.2 (Zhou et al. 2023) using default parameters. Omni-C data provided a mean coverage of 93.3-fold, comprising 298.7 million intra-scaffold and 251.2 million inter-scaffold contacts.

A whole-genome Hi-C contact map was generated for scaffolds >10 Mbp (94.4% of the scaffolded assembly) (Supplementary File 1, Figure S1.2). Read-pair positions from the deduplicated Hi-C alignments were translated to scaffold coordinates using the YaHS AGP file and binned into a genome-wide contact matrix at 100 kb resolution and visualized in Python v3.10.14 with NumPy v1.26.4 and Matplotlib v3.9.1 (Hunter, 2007). The 25 largest scaffolds (> 3 Mbp) in the assembly were used for downstream analyses.

### Gene prediction and assessment

Transposable elements and repeats were detected using EDTA package v. 2.0.0 (Ou et al. 2019), RepeatModeler v. 2.0.6 (Flynn et al. 2020), and RepeatMasker v. 4.1.8 (Smit et al. 2013) using default parameters, with a *de novo* RepeatModeler database and Dfam as references. Repeat annotations were converted to BED format and merged into non-redundant intervals using BEDTools v2.30.0 (Quinlan 2014; sort and merge), generating a consensus repeat set (Supplementary File 4). Soft- and hard-masked genomes were generated using bedtools maskfasta.

Protein-coding genes were predicted using BRAKER3 (Stanke et al. 2008; Gabriel et al. 2024) and TSEBRA (Gabriel et al. 2021). Short-read (SPLiT-seq) and long-read (Iso-Seq) RNA data from Álvarez-Campos et al. (2024) were aligned to the genome as transcriptional evidence. BRAKER3 was first run using short-read RNA evidence alone, then with additional protein evidence from Clitellata (Annelida) sequences retrieved from NCBI using Entrez Direct (esearch and efetch). Both BRAKER3 outputs were subsequently combined with long-read RNA evidence using TSEBRA v1.1.2.5 (--keep_gtf), prioritising transcript evidence for the final gene predictions. BUSCO v. 5.8.2 for the Lophotrochozoa v12.2 was used to estimate completeness. Taxonomic content of the remaining scaffolds was assessed using BlobTools (Laetsch and Blaxter 2017) and DIAMOND searches against the NCBI nr database (E-value cutoff: 1e-5). The three best protein hits per scaffold were used to assess taxonomic identity, identifying scaffold_24 as bacterial contamination, which was removed. The remaining 24 scaffolds were assessed for telomeric and centromeric repeats using quartet v.1.3.1 (Lin et al. 2023) (Supplementary File 2) and retained for downstream analyses.

### Functional annotation

Functional annotation was performed using InterProScan v. 5.76-107.0 (Jones et al., 2014) with default databases eggNOG-mapper v. 2.1.3 (Cantalapiedra et al., 2021), using default parameters. Both tools provided Gene Ontology (GO) annotations across biological process (BP), molecular function (MF) and cellular component (CC) categories, while eggNOG-mapper additionally provided COG and KEGG annotations.

### Phylogenomic analysis

Chromosome-level annelid genomes and annotations were obtained from Lewin et al. (2024) and references within. *Pecten maximus* was included as an outgroup, and its genome assembly and annotation were downloaded from NCBI (GCA_902652985.1). Single-copy orthologs were identified with OrthoFinder v. 2.5.5 (Emms and Kelly, 2019). Protein sequences of each ortholog were aligned with MAFFT v. 7.525 (Katoh and Standley, 2013), trimmed with ClipKIT v. 2.7.0 (Steenwyk et al. 2020) and all sequences concatenated with AMAS v. 1.0 (Borowiec, 2016). Maximum-likelihood gene trees were inferred independently for each trimmed orthologue alignment using IQ-TREE v. 3.0.1 (Wong et al. 2026) with ModelFinder (-m MFP) in parallel (using GNU Parallel v20251122). The resulting maximum-likelihood gene trees were used to infer a species tree using ASTER (Zhang et al. 2025), implementing ASTRAL-IV. The species tree was rooted designating *P. maximus* as the outgroup.

CAFE5 was used to examine gene family expansions and contractions. The phylogenetic tree was converted into an ultrametric tree with the chronos function implemented in the R package ape v. 5.8-1 (Paradis and Schliep, 2019), using divergence time estimates between *P. maximus* and *L. terrestris*, and between *L. terrestris* and *H. manillensis*, obtained from the TimeTree database (Kumar et al. 2022).

Orthogroup copy number counts were obtained from OrthoFinder output (Orthogroups.GeneCount.tsv), and gene families containing ≥100 copies were removed. CAFE5 was first run using the ultrametric tree and filtered gene counts to estimate an error model. The estimated error model (-eBase_error_model.txt) was used in downstream analyses, and CAFE5 was run using the base model. The output of CAFE5 was visualized using CafePlotter 0.2.0 (https://github.com/moshi4/CafePlotter). Functional annotations for significantly (*p* < 0.05) expanded and contracted gene families were obtained from the InterProScan and EggNOG annotations described above.

Animal silhouettes were obtained from PhyloPic (https://www.phylopic.org). *Owenia fusiformis* silhouette created by Anne Weigert and Christoph Bleidorn, *P. leidyi* silhouette by Duygu Özpolat, and *Hirudo medicinalis* silhouette (representing *Hirudinaria manillensis*) by Karl Ragnar Gjertsen/T. Michael Keesey. Images used under licence (CC BY-NC-SA 3.0).

### Genome assembly and annotation deposition

The assembly and annotation used in this study are available on Figshare (see Data Availability). NCBI processing excluded non-coding transcripts, 27 protein models shorter than 10 amino acids and 38 contamination-flagged scaffolds and grouped overlapping gene models sharing coding exons as isoforms. The resulting assembly comprises 162 scaffolds (660.2 Mb), with 22,909 genes and 28,447 protein-coding mRNAs.

## Supplementary Material

Supplementary File 1: Genome assembly statistics (pdf).

Supplementary File 2: Telomeric and centromeric repeats (pdf).

Supplementary File 3: Genome assembly summary for clitellates (pdf).

Supplementary File 4: Repeat element annotation (pdf)

Supplementary File 5: Functional annotation (pdf)

## Supporting information

Supplementary File 1_Genome assembly statistics

Supplementary File 2_Telomeric and centromeric Repeats

Supplementary File 3_Genome assembly summary for clitellates

Supplementary File 4_Repeat Element annotation

Supplementary File 5_Functional annotation

## Acknowledgments

We thank Ryan Null for his constructive suggestions and help with this manuscript. We thank Irene del Olmo for her help in searching for and selecting the SEM images of *P. leidyi* used in Fig. 1B.

## Data availability

All data and supplementary materials generated in this study are available on Figshare (https://doi.org/10.6084/m9.figshare.35111863) and through NCBI under BioProject PRJNA1563028 and BioSample SAMN65333847. All code used in the analyses is available on GitHub (https://doi.org/10.5281/zenodo.24516744).

