## Supplementary File 1_Genome assembly statistics for "The annotated chromosome-level genome assembly of the water nymph worm *Pristina leidyi* (Annelida: Clitellata: Naididae), a model species for regeneration and asexual reproduction"

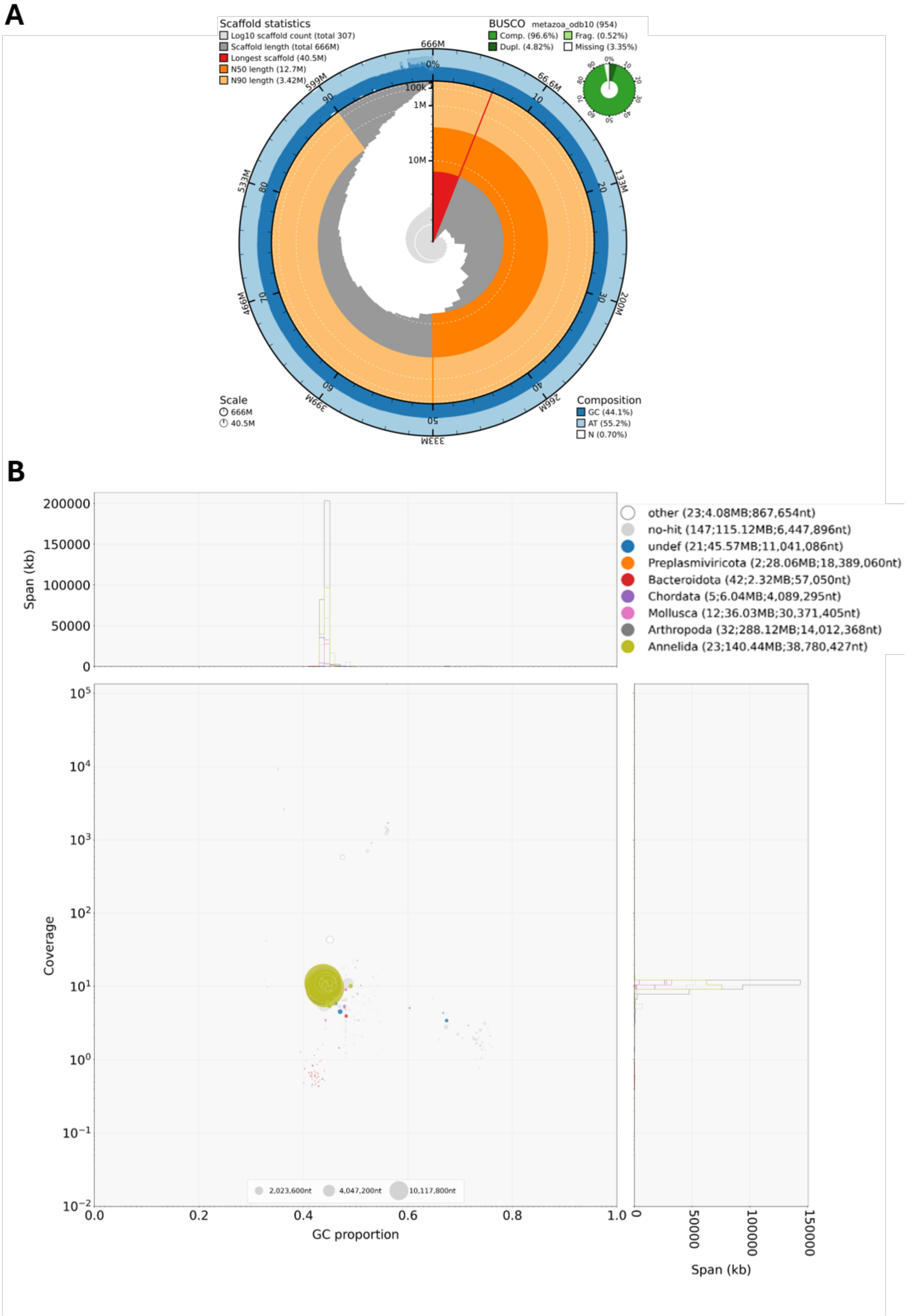


**Figure S1.1.** Genome assembly statistics for *P. leidyi* prior to chromosome-level scaffolding. **(A)** Snailplot and BUSCO gene completeness assessment of the final assembly. **(B)** Blobplot displaying the distribution of the *de novo* assembly by GC content and sequencing coverage.

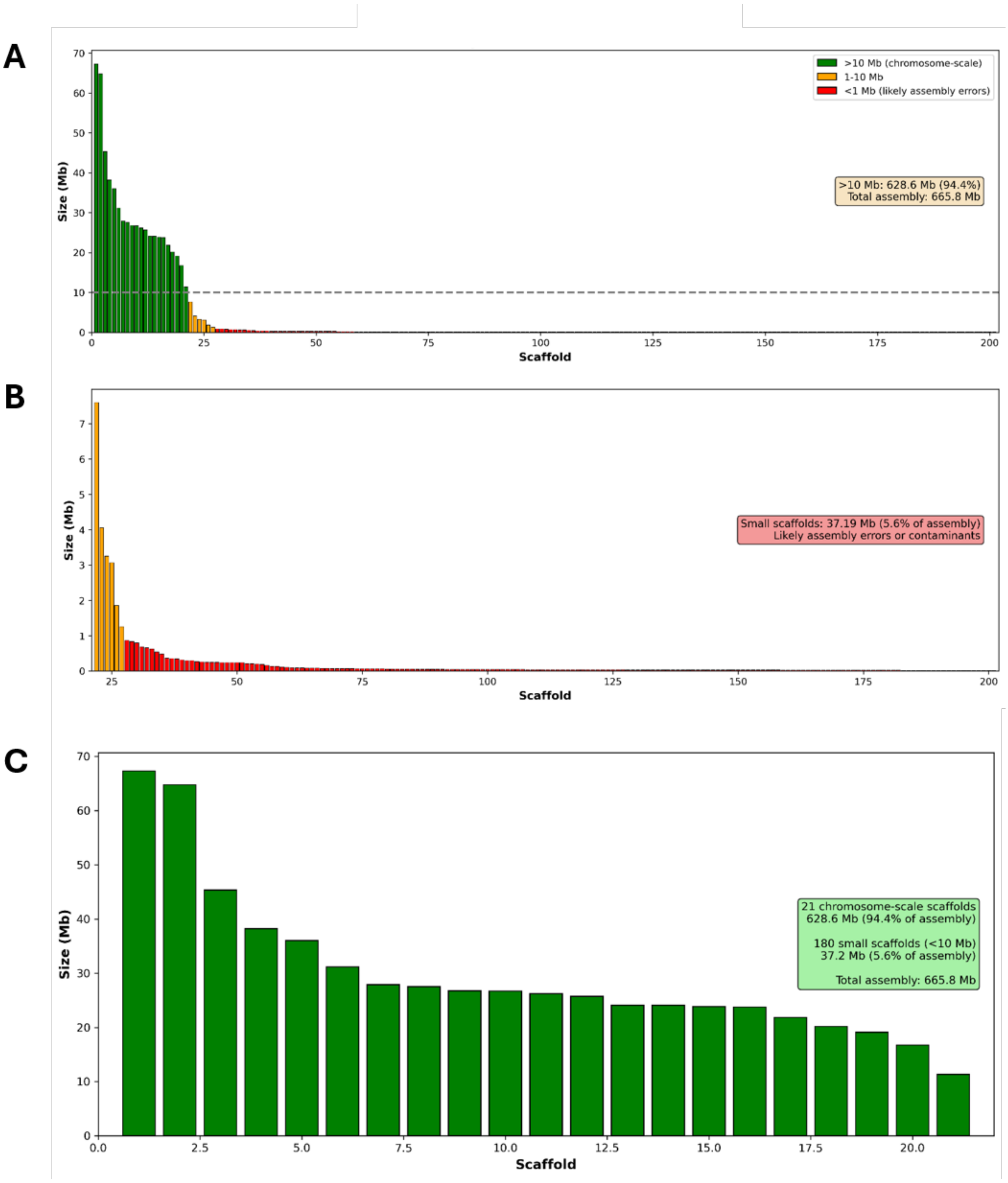



**Figure S1.2.** Scaffold size distribution of the *Pristina leidyi* genome assembly after chromosome-level scaffolding using Hi-C data. The 201 scaffolds are ranked by size, with scaffolds >10 Mb highlighted in green, scaffolds between 1–10 Mb in orange, and scaffolds <1 Mb in red. (A) Complete scaffold size distribution. The dashed line indicates the 10 Mb threshold used to identify chromosome-scale scaffolds. (B) Enlarged view of <10 Mb scaffolds. (C) The collapsed haploid genome assembly contained in 21 chromosome-scale scaffolds.

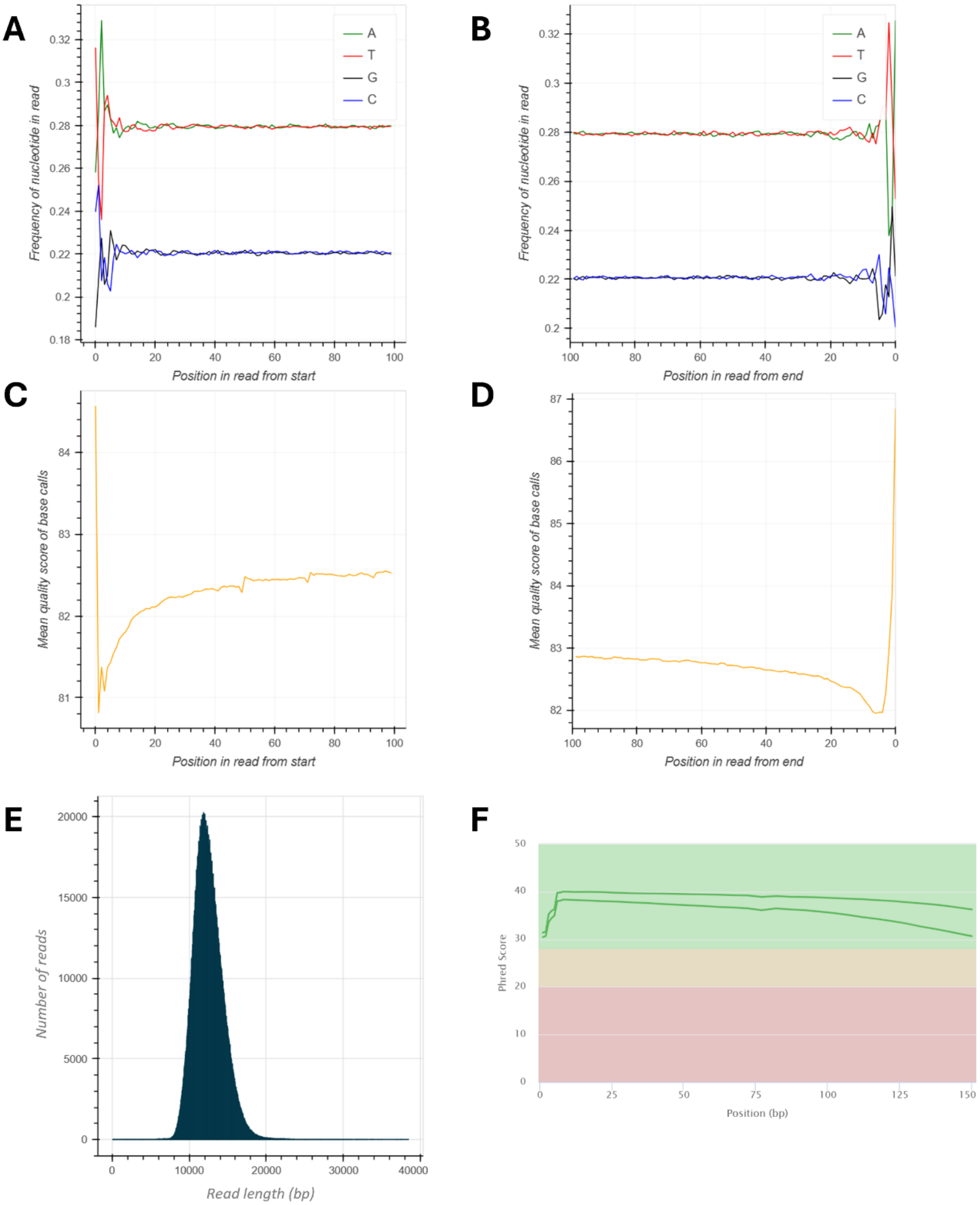


**Figure S1.3.** Quality assessment of sequencing data. (A–E) Quality assessment of PacBio reads using NanoQC, showing nucleotide composition across read positions (A, B), mean base-call quality scores across read positions (C, D), and read-length distribution (E). (F) Per-base sequence quality of Omni-C reads assessed using FastQC.

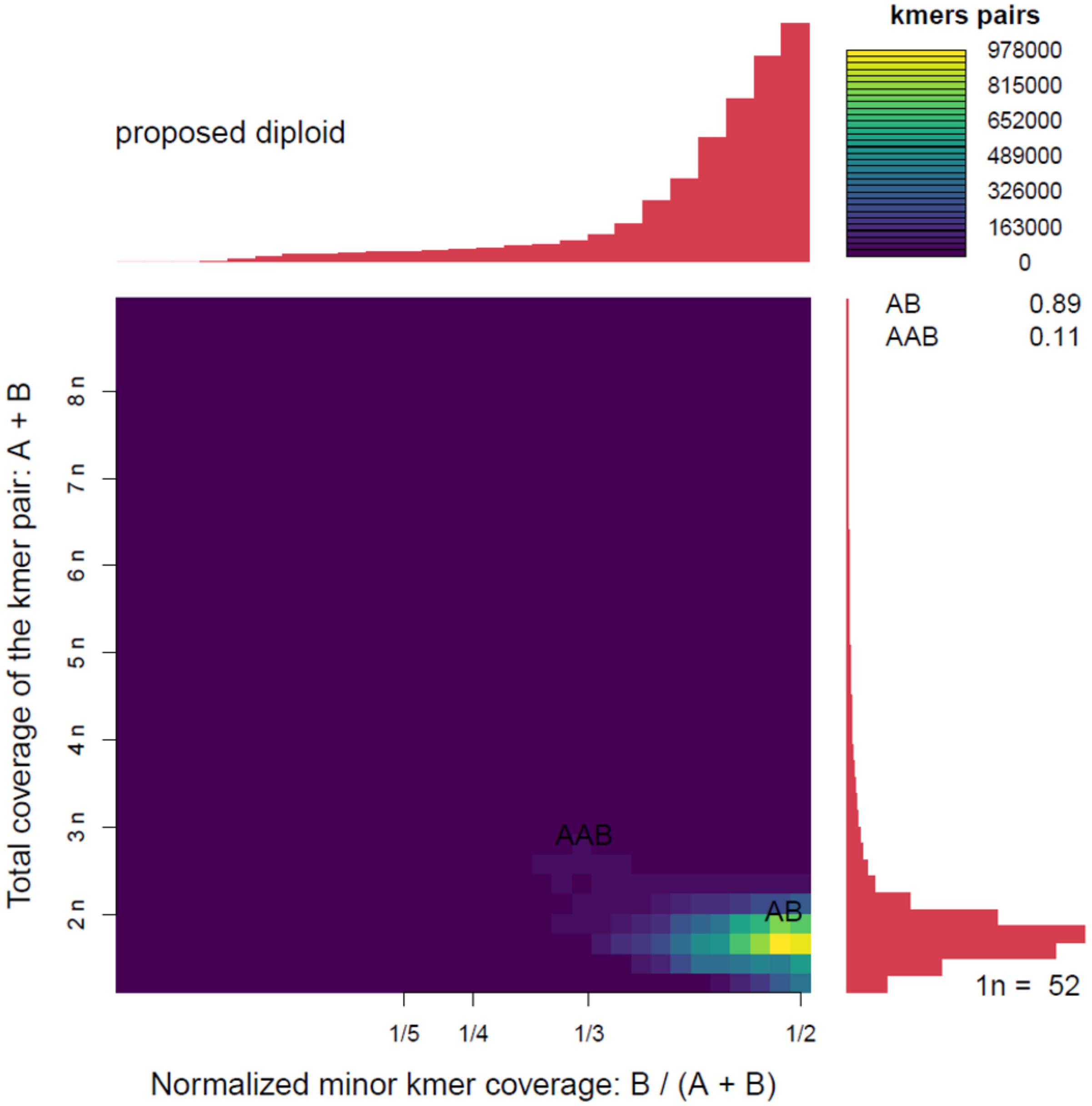


**Figure S1.4.** Smudgeplot analysis of k-mer pairs for the *Pristina leidyi* genome. The plot shows the distribution of total k-mer coverage (A + B) across different allelic ratios (1/5, 1/4, 1/3, and 1/2).
