## Supplementary File 2_Telomeric and centromeric Repeats for "The annotated chromosome-level genome assembly of the water nymph worm *Pristina leidyi* (Annelida: Clitellata: Naididae), a model species for regeneration and asexual reproduction"

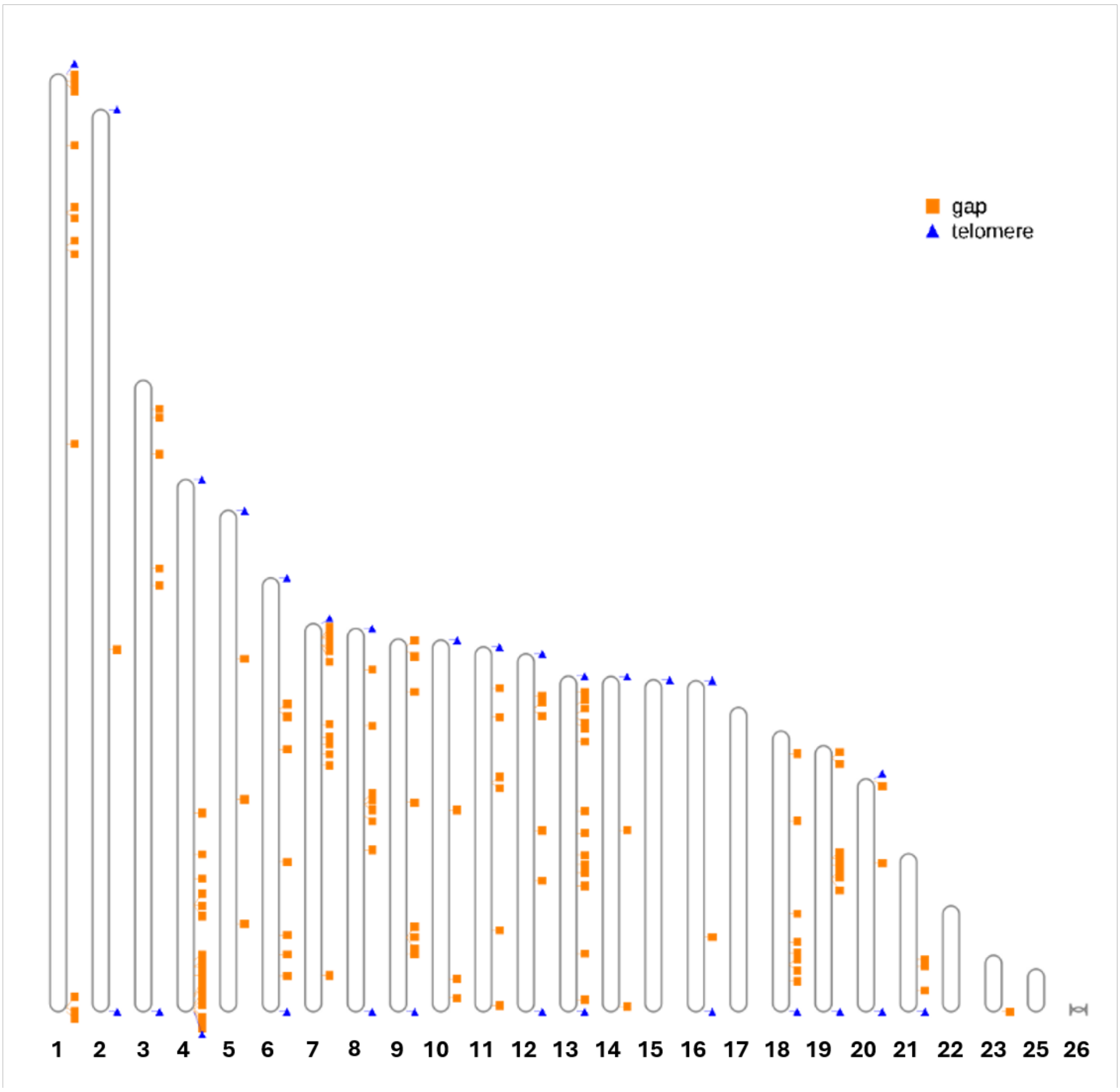


**Figure S2.1.** Telomeric repeats identified in *Pristina leidyi* across the 25 retained scaffolds.

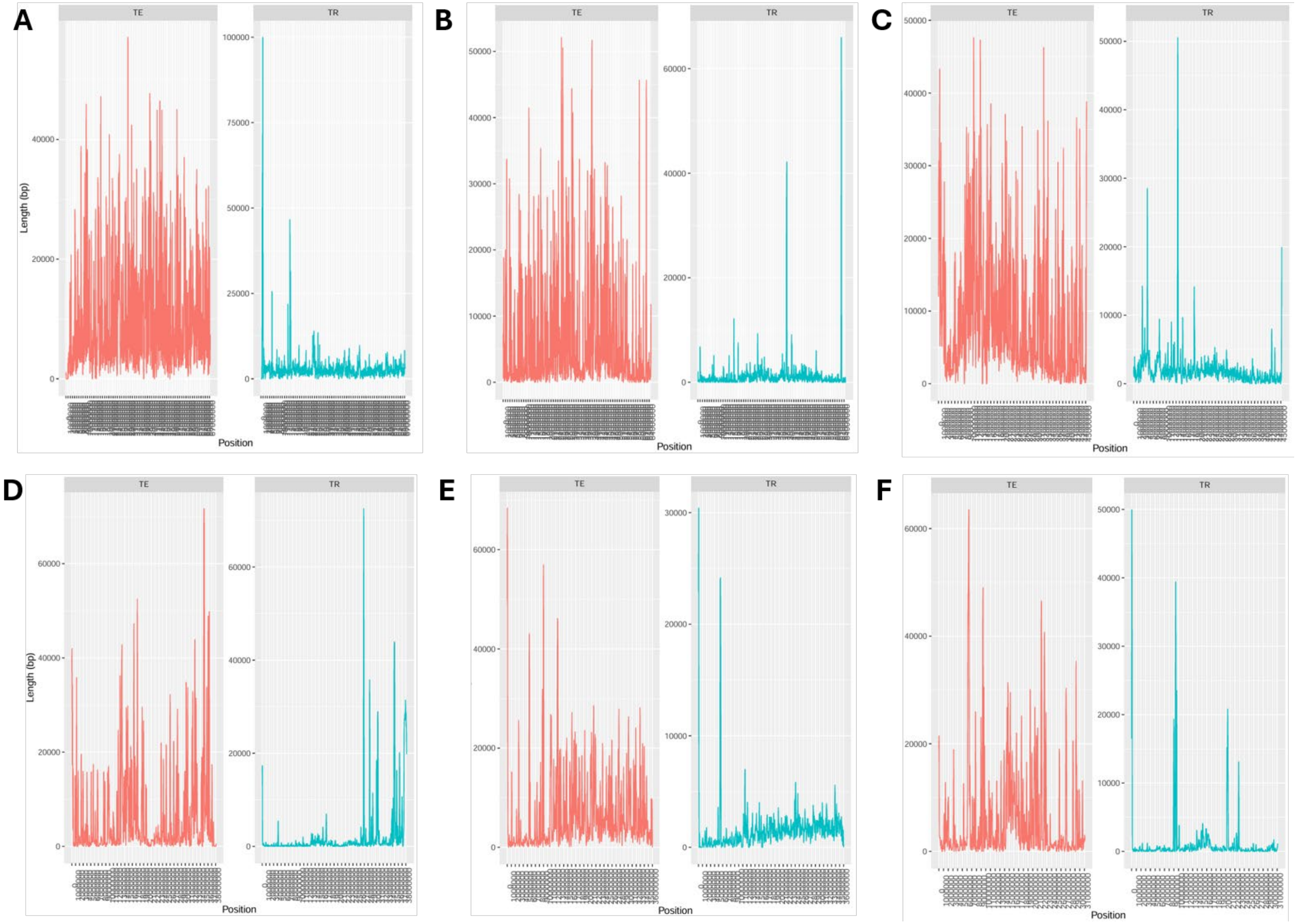



**Figure S2.2.** Distribution of transposable element (TE) and tandem repeat (TR) sequences across scaffolds 1-6 (A-F) of *Pristina leidyi*. Repeat length is plotted against genomic position, with tandem repeat distributions used to assess candidate centromeric regions.

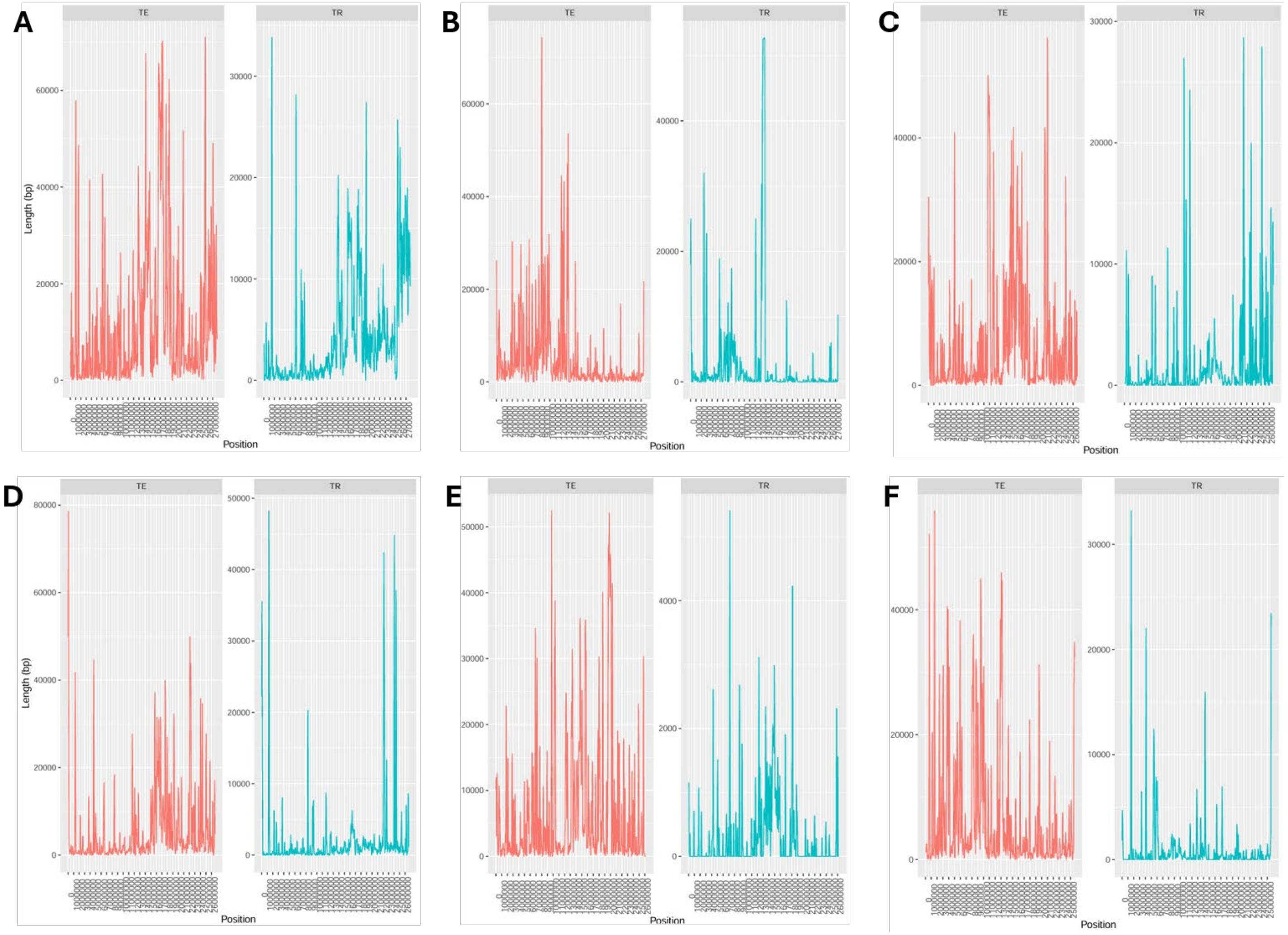


**Figure S2.3.** Distribution of transposable element (TE) and tandem repeat (TR) sequences across scaffolds 7-12 (A-F) of *Pristina leidyi*. Repeat length is plotted against genomic position, with tandem repeat distributions used to assess candidate centromeric regions.

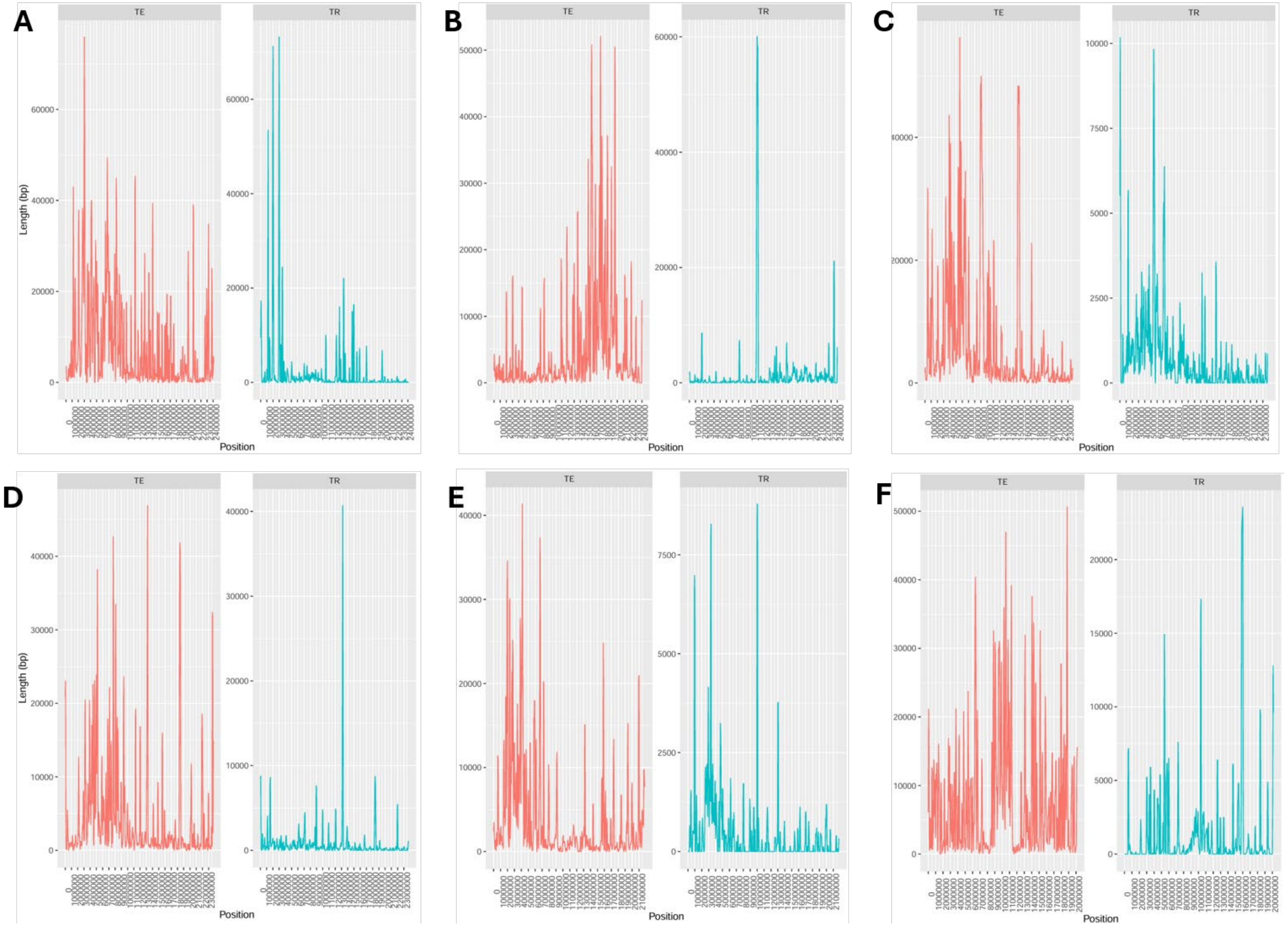



**Figure S2.4.** Distribution of transposable element (TE) and tandem repeat (TR) sequences across scaffolds 13-18 (A-F) of *Pristina leidyi*. Repeat length is plotted against genomic position, with tandem repeat distributions used to assess candidate centromeric regions.

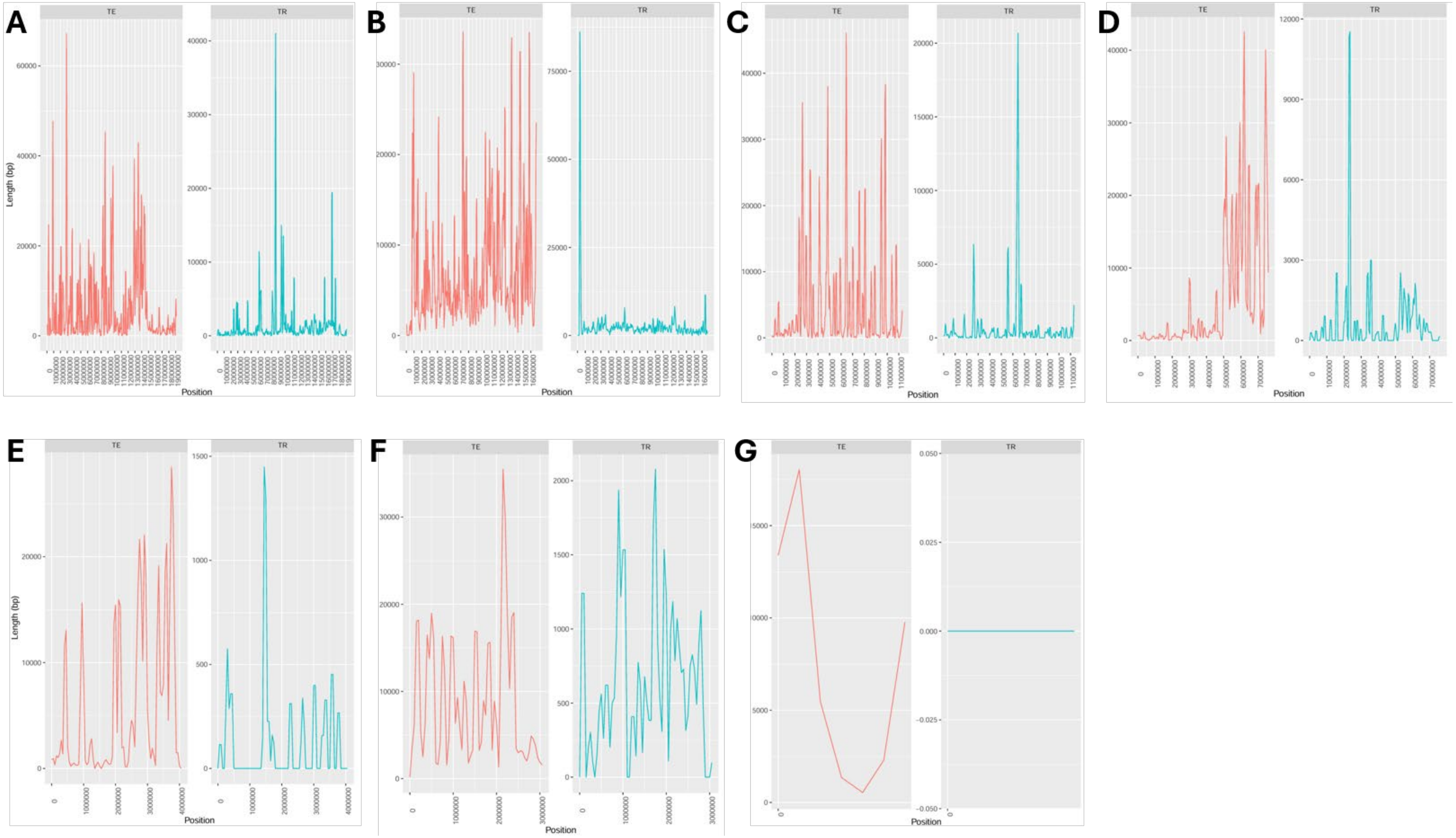



**Figure S2.5.** Distribution of transposable element (TE) and tandem repeat (TR) sequences across scaffolds 19-23 (A-3) and 25-25 (F-G) of *Pristina leidyi*. Repeat length is plotted against genomic position, with tandem repeat distributions used to assess candidate centromeric regions.
