## Supplementary File 3_Genome assembly summary for clitellates for "The annotated chromosome-level genome assembly of the water nymph worm *Pristina leidyi* (Annelida: Clitellata: Naididae), a model species for regeneration and asexual reproduction"

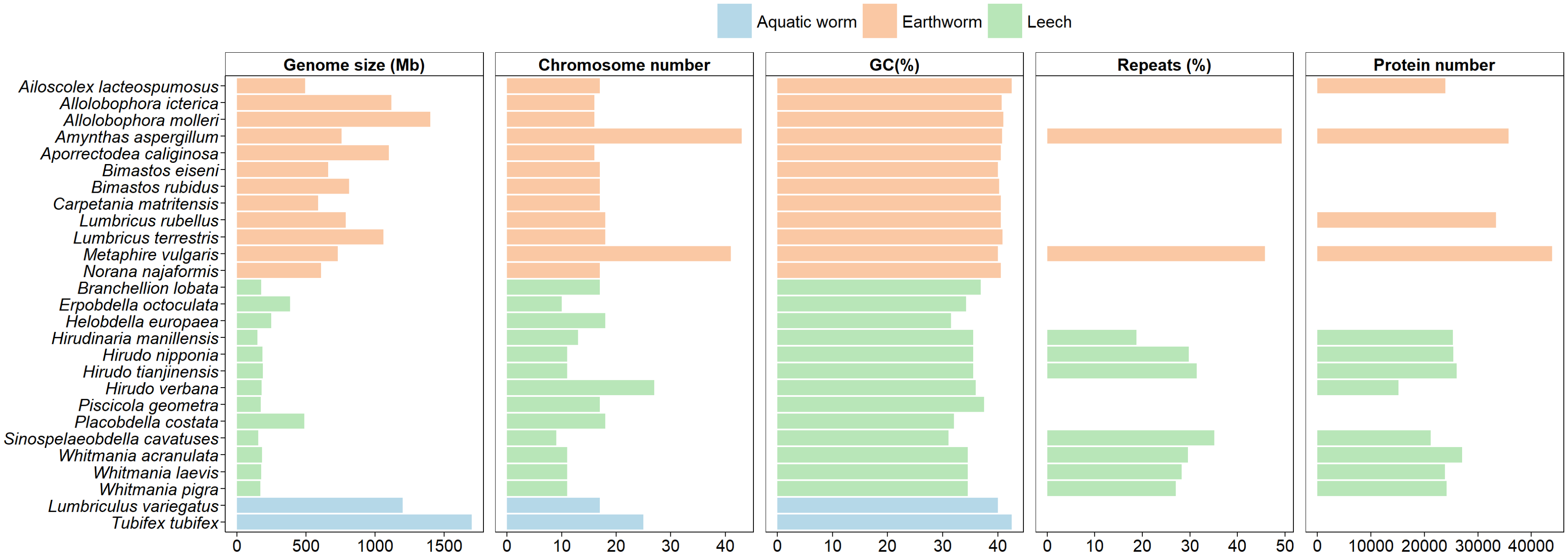


**Figure S3.1.** Genomic features of Clitellata species. Bar plots displaying genome size (Mb), chromosome number, GC content (%), repeat elements (%), and protein number across 27 species.

**Table S3.1.** Genomic features of Clitellata species.

| Group | Species | Genome size (Mb) | Chromosome number | GC (%) | Repeats (%) | Protein number | Reference |
|---|---|---|---|---|---|---|---|
| Earthworm | *Ailoscolex lacteospumosus* | 493 | 17 | 42.48 | | 23,944 | Novo et al. 2026 |
| Earthworm | *Allolobophora icterica* | 1,120 | 16 | 40.7 | | | Sherlock et al. 2024 |
| Earthworm | *Amynthas aspergillum* | 758.86 | 43 | 40.76 | 49.33 | 35,723 | Peng et al. 2025 |
| Earthworm | *Bimastos eiseni* | 660.5 | 17 | 40 | | | Brown et al. 2024 |
| Earthworm | *Bimastos rubidus* | 812.74 | 17 | 40.2 | | | Sherlock et al. 2025 |
| Earthworm | *Lumbricus rubellus* | 788 | 18 | 40.5 | | 33,426 | Short et al. 2023 |
| Earthworm | *Lumbricus terrestris* | 1,060 | 18 | 40.8 | | | Baxter et al. 2023 |
| Earthworm | *Metaphire vulgaris* | 729 | 41 | 40 | 45.8 | 43,842 | Jin et al. 2020 |
| Earthworm | *Carpetania matritensis* | 588.4 | 17 | 40.5 | | | GCA_964026615.1 (NCBI database) |
| Earthworm | *Norana najaformis* | 608.4 | 17 | 40.5 | | | GCA_964023275.1 (NCBI database) |
| Earthworm | *Aporrectodea caliginosa* | 1,100 | 16 | 40.5 | | | GCA_977118385.1 (NCBI database) |
| Earthworm | *Allolobophora molleri* | 1,400 | 16 | 41 | | | GCA_977964375.1 (NCBI database) |
| Leech | *Branchellion lobata* | 174.1 | 17 | 36.9 | | | Goffredi et al. 2025 |
| Leech | *Erpobdella octoculata* | 386.12 | 10 | 34.2 | | | Skipp et al. 2025 |
| Leech | *Hirudinaria manillensis* | 148.59 | 13 | 35.5 | 18.75 | 25,331 | Liu et al. 2023 |
| Leech | *Hirudo nipponia* | 183.08 | 11 | 35.5 | 29.77 | 25,392 | Zhao et al. 2024 |
| Leech | *Hirudo tianjinensis* | 188.31 | 11 | 35.5 | 31.45 | 26,070 | Zhao et al. 2024 |
| Leech | *Hirudo verbana* | 178 | 27 | 36 | | 15,195 | Manzano-Marín et al. 2026 |
| Leech | *Piscicola geometra* | 171.1 | 17 | 37.5 | | | Do et al. 2023 |
| Leech | *Sinospelaeobdella cavatuses* | 153 | 9 | 31.05 | 35.16 | 21,180 | Yao et al. 2024 |
| Leech | *Whitmania acranulata* | 181.72 | 11 | 34.5 | 29.55 | 27,069 | Zhao et al. 2025 |
| Leech | *Whitmania laevis* | 173.87 | 11 | 34.5 | 28.28 | 23,818 | GCA_041381185.1 (NCBI database) |
| Leech | *Whitmania pigra* | 169.35 | 11 | 34.5 | 27.02 | 24,156 | Liu et al. 2024 |
| Leech | *Helobdella europaea* | 247.1 | 18 | 31.5 | | | GCA_974392615.1 (NCBI database) |
| Leech | *Placobdella costata* | 488.2 | 18 | 32 | | | GCA_964276725.1 (NCBI database) |
| Aquatic worm | *Tubifex tubifex* | 1,700 | 25 | 42.5 | | | GCA_059746215.1 (NCBI database) |
| Aquatic worm | *Lumbriculus variegatus* | 1,200 | 17 | 40 | | | GCA_056247715.1 (NCBI database) |
