## Supplementary File 4_Repeat Element annotation for "The annotated chromosome-level genome assembly of the water nymph worm *Pristina leidyi* (Annelida: Clitellata: Naididae), a model species for regeneration and asexual reproduction"

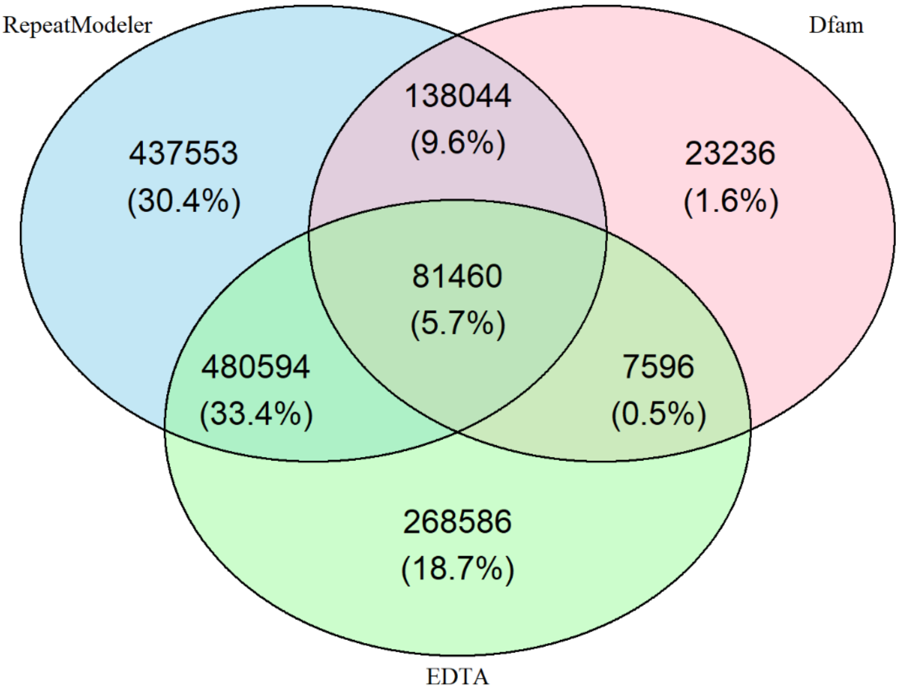


**Figure S4.1.** Repeat annotation statistics for the *Pristina leidyi* genome. Values represent the total base pairs (bp) and percentage of the assembly identified by each repeat-masking method.

**Table S4.1.** Non-redundant repeat annotation statistics for the *Pristina leidyi* genome.

| Repeat Class | Size (bp) | Percentage |
| --- | --- | --- |
| DNA transposons | 124972573 | 19.4173 |
| LTR | 41467083 | 6.4428 |
| Unclassified | 35736019 | 5.5524 |
| LINE | 19348447 | 3.0062 |
| Helitrons | 19009591 | 2.9536 |
| Simple_repeats | 4277277 | 0.6646 |
| SINE | 427898 | 0.0665 |
| Low_complexity | 150082 | 0.0233 |
| RNA_genes | 43487 | 0.0068 |
| Satellite | 18062 | 0.0028 |
| PLE_retrotransposons | 5522 | 0.0009 |
| Artifact | 216 | 0.00008 |
| **Total** | **245456257** | **38.1371** |

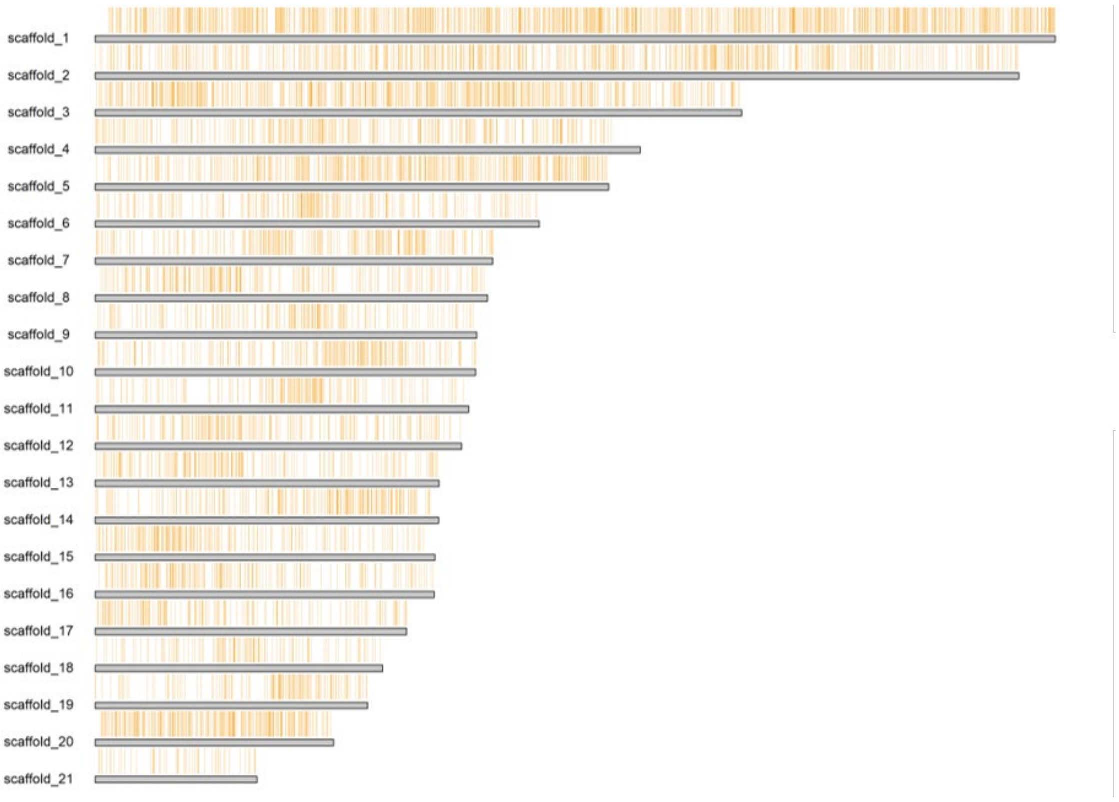


**Figure S4.2.** RIdeogram of the 21 chromosome-length scaffolds of *Pristina leidyi* showing the genomic distribution of DNA transposons (1kb windows).

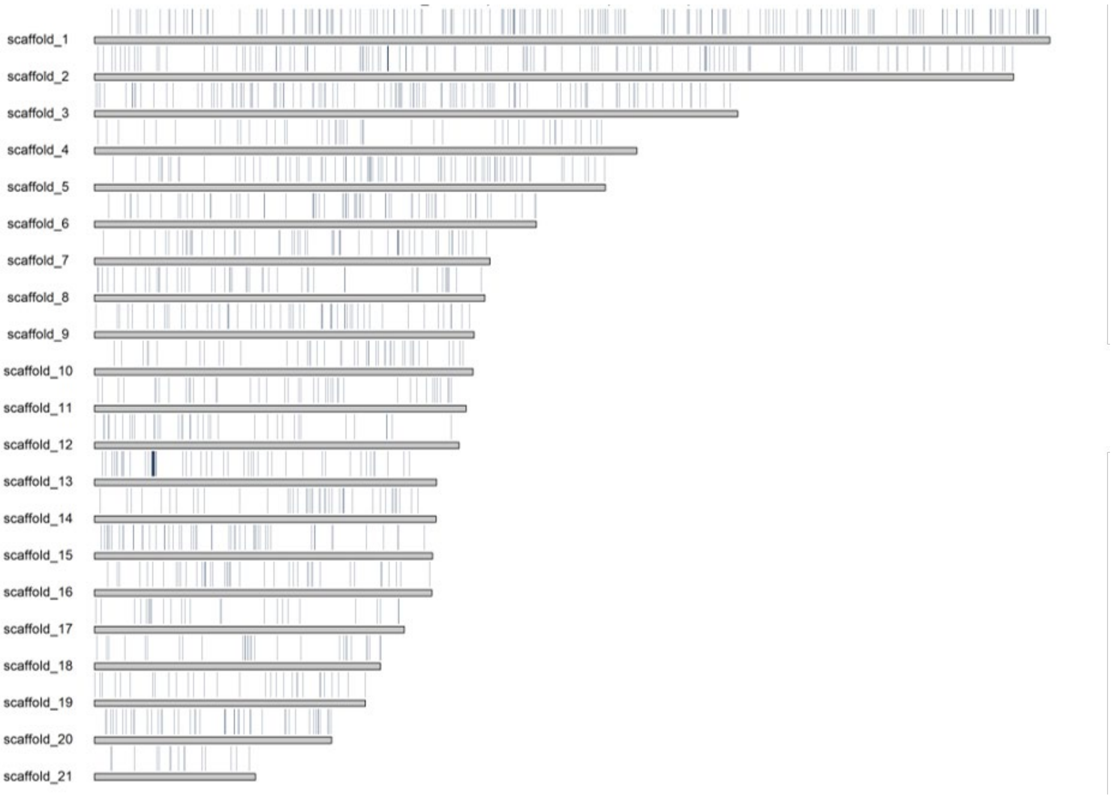


**Figure S4.3.** RIdeogram of the 21 chromosome-length scaffolds of *Pristina leidyi* showing the genomic distribution of LTR (1kb windows).

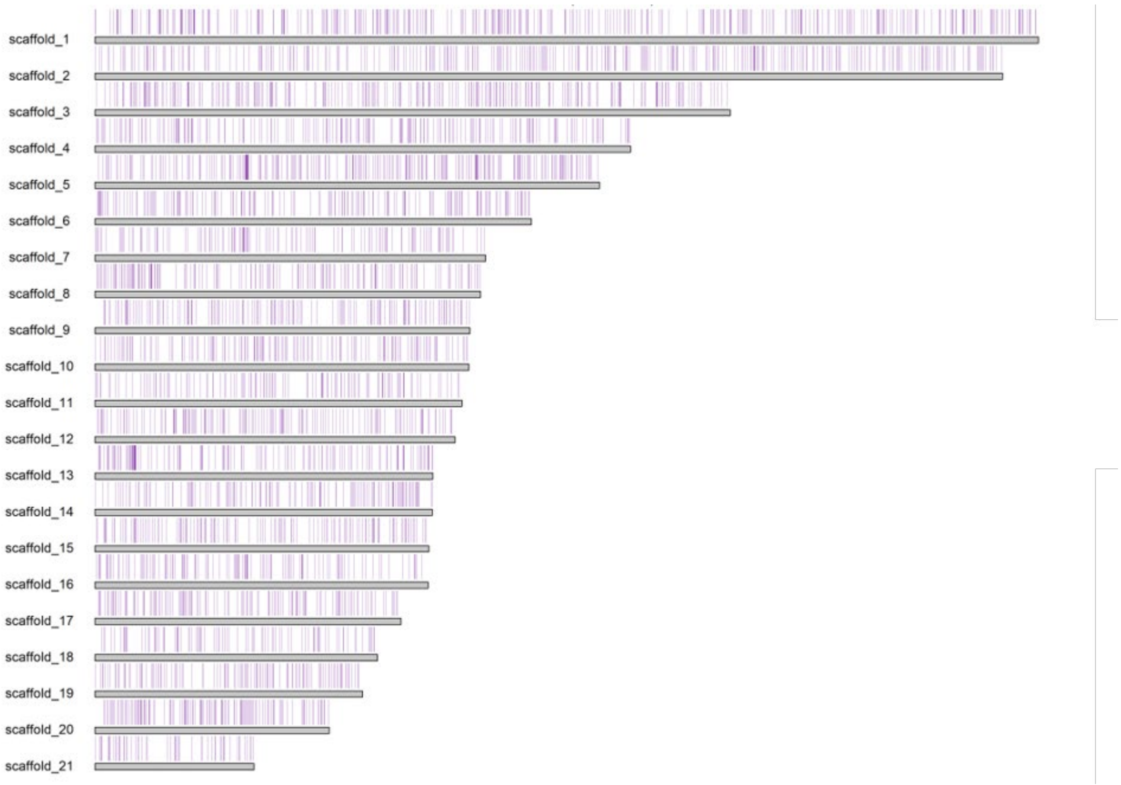


**Figure S4.4.** RIdeogram of the 21 chromosome-length scaffolds of *Pristina leidyi* showing the genomic distribution of Unclassified repeats (1kb windows).

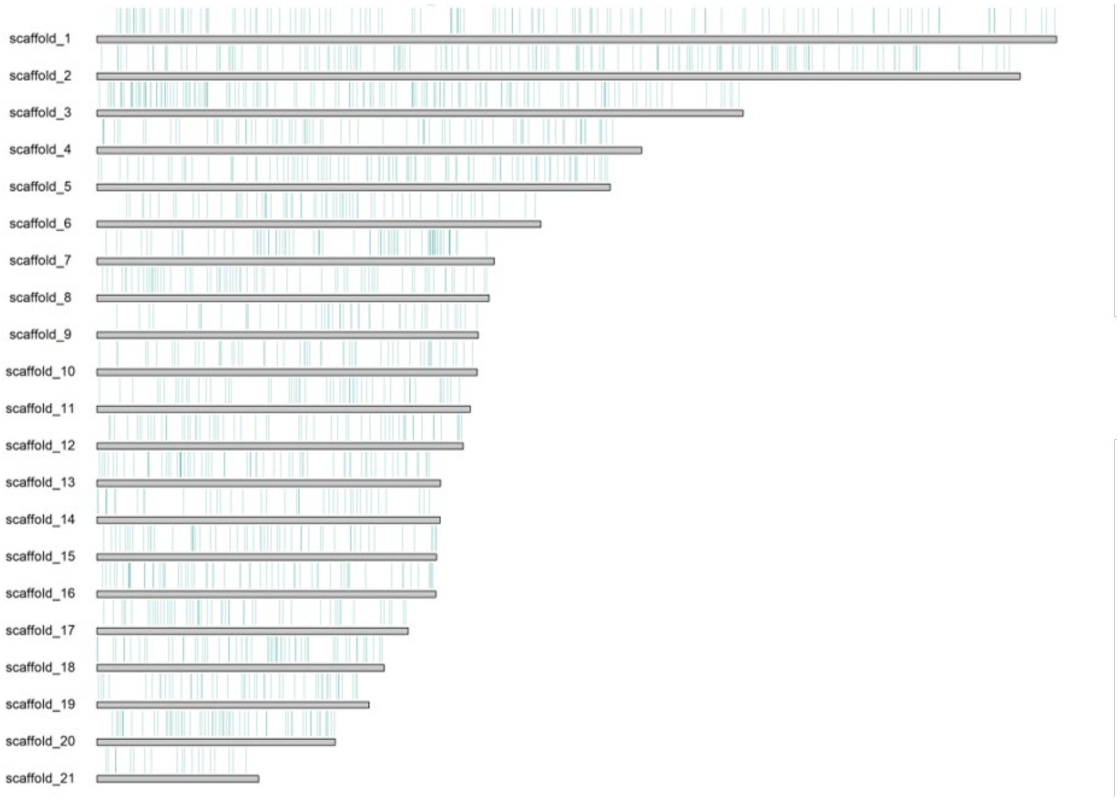


**Figure S4.5.** RIdeogram of the 21 chromosome-length scaffolds of *Pristina leidyi* showing the genomic distribution of LINE (1kb windows).

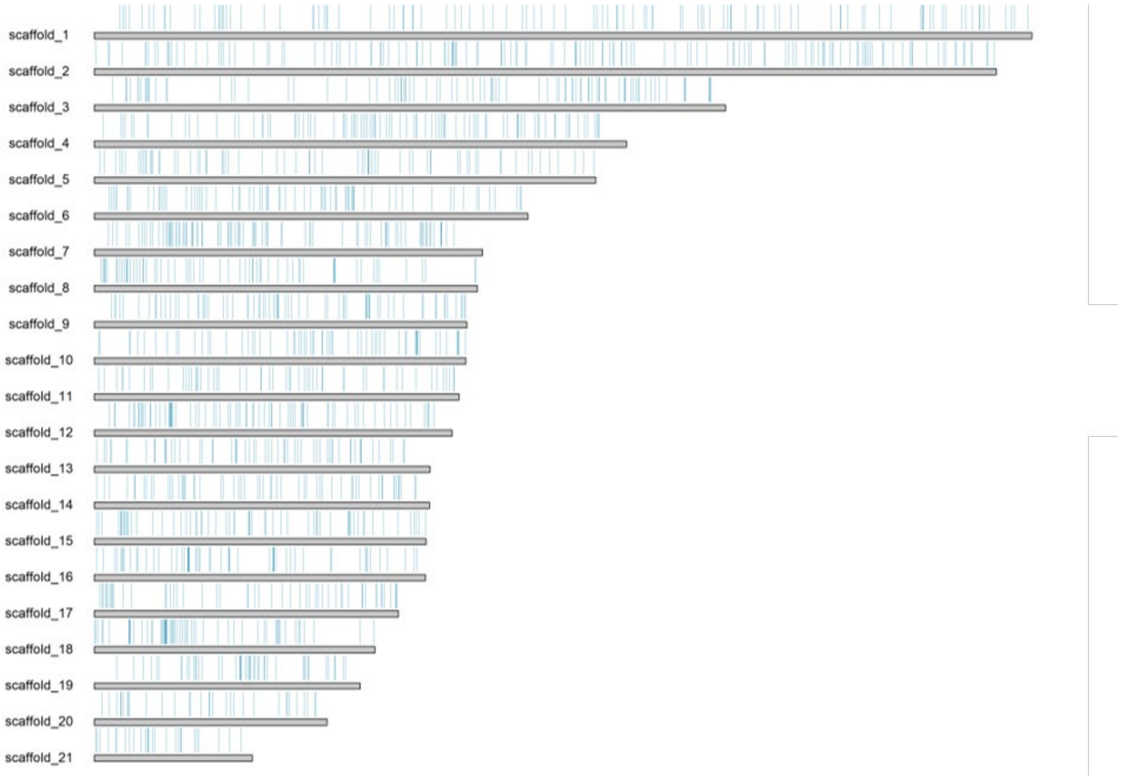


**Figure S4.6.** RIdeogram of the 21 chromosome-length scaffolds of *Pristina leidyi* showing the genomic distribution of Helitrons (1kb windows).

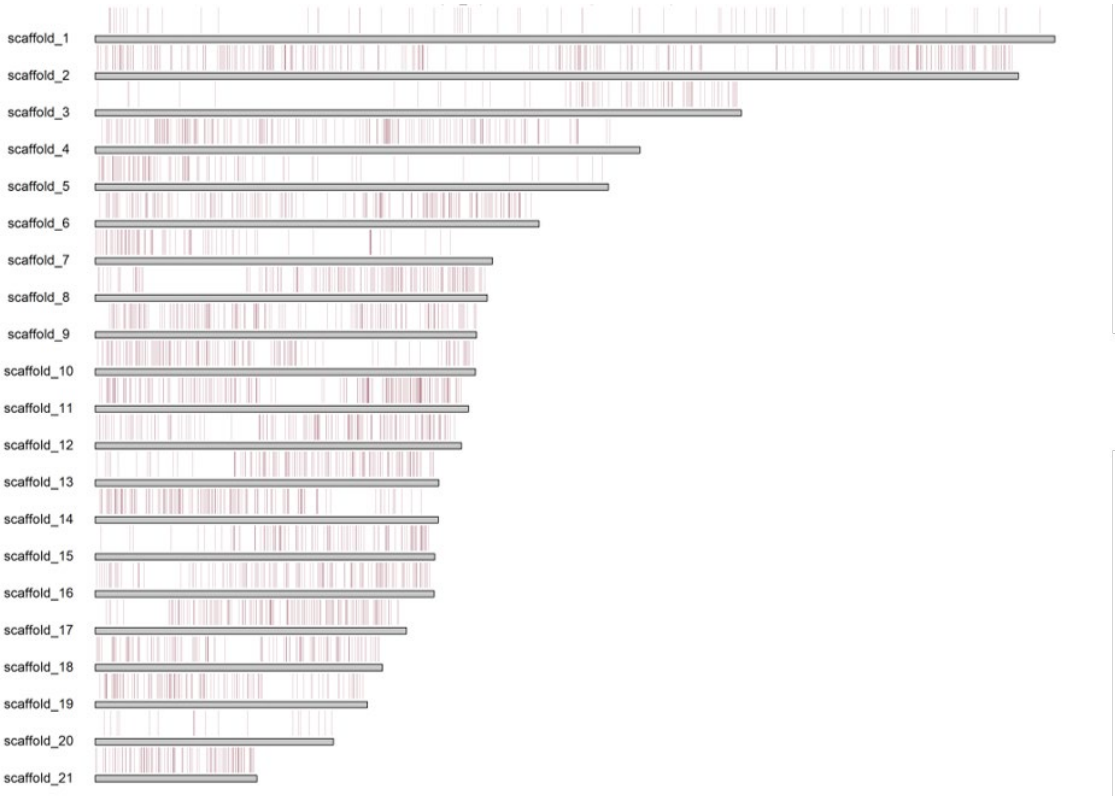


**Figure S4.7.** RIdeogram of the 21 chromosome-length scaffolds of *Pristina leidyi* showing the genomic distribution of Simple repeats (1kb windows).

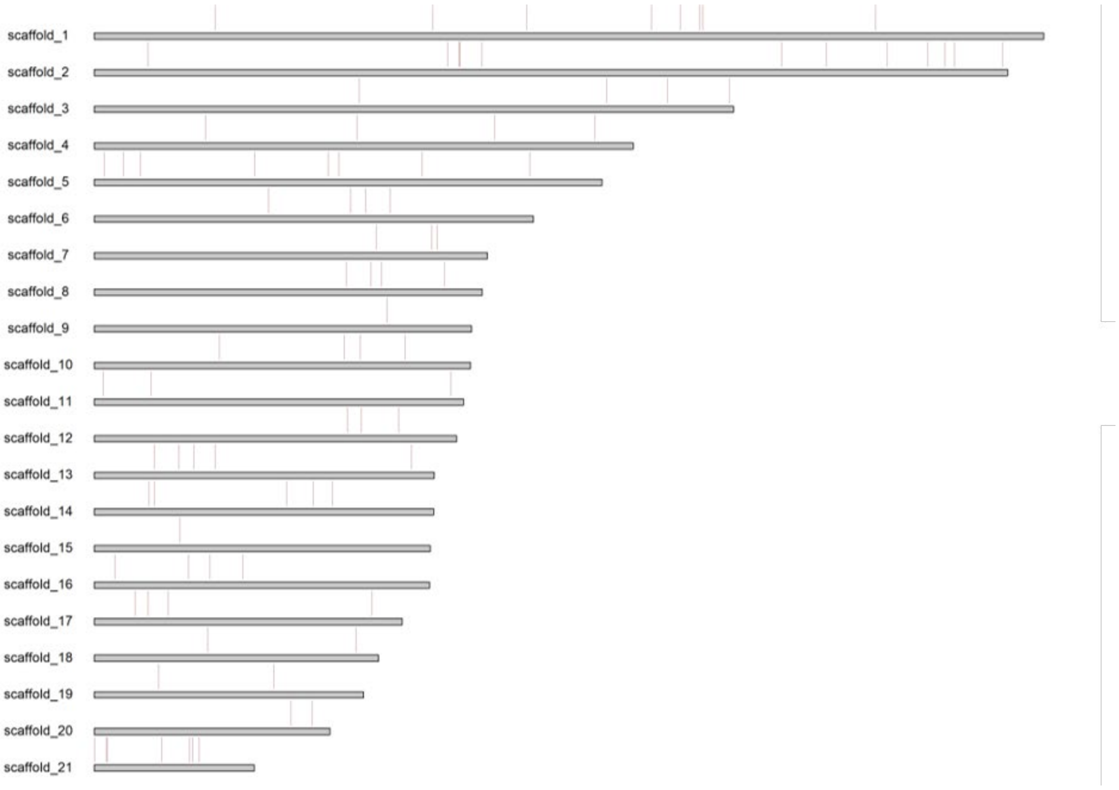


**Figure S4.8.** RIdeogram of the 21 chromosome-length scaffolds of *Pristina leidyi* showing the genomic distribution of SINE (1kb windows).

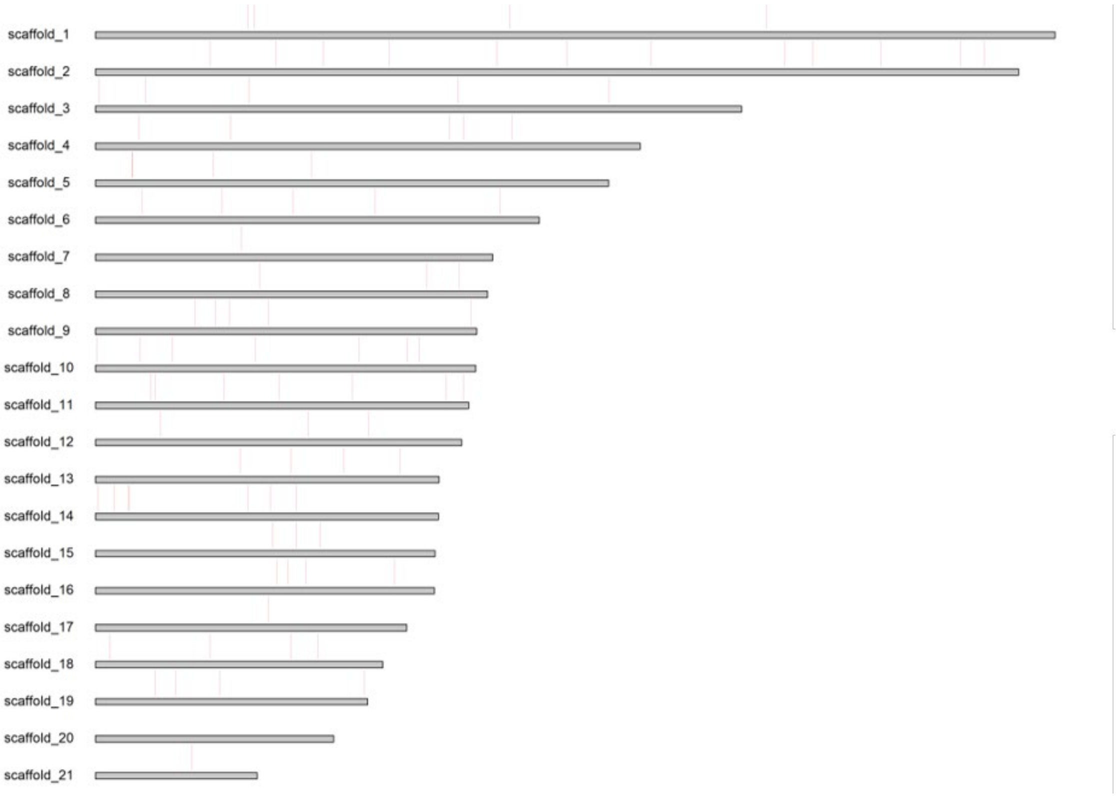


**Figure S4.9.** RIdeogram of the 21 chromosome-length scaffolds of *Pristina leidyi* showing the genomic distribution of Low complexity repeats (1kb windows).

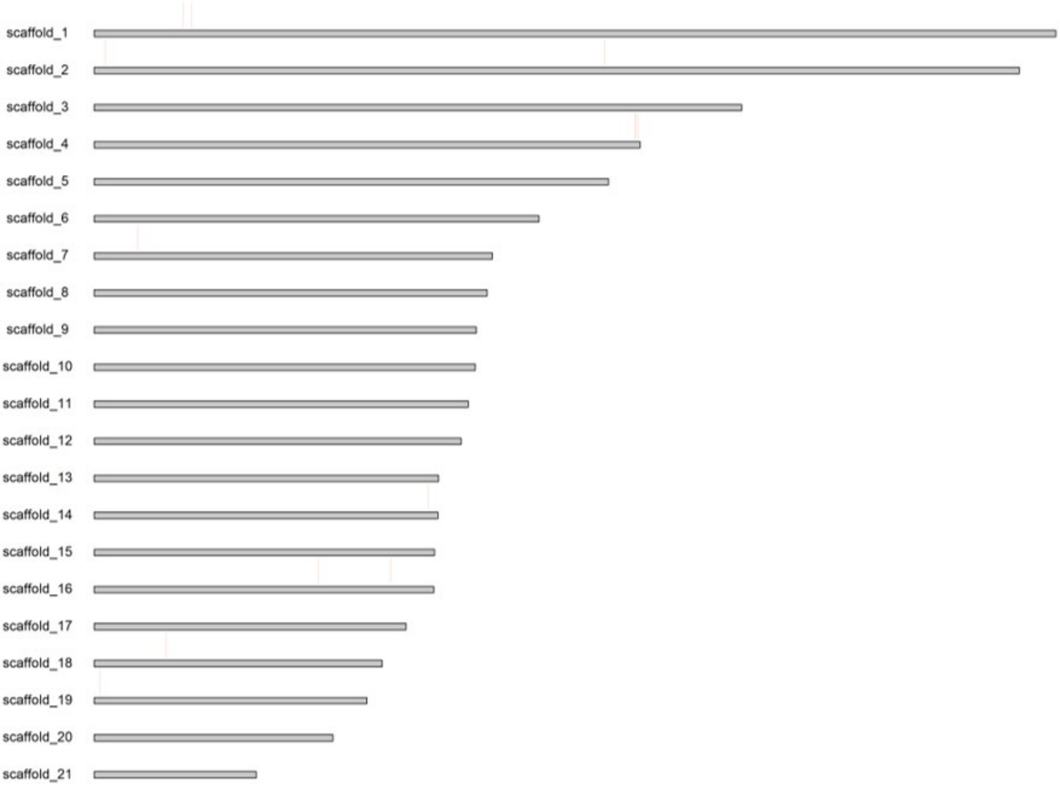


**Figure S4.10.** RIdeogram of the 21 chromosome-length scaffolds of *Pristina leidyi* showing the genomic distribution of RNA genes (1kb windows).

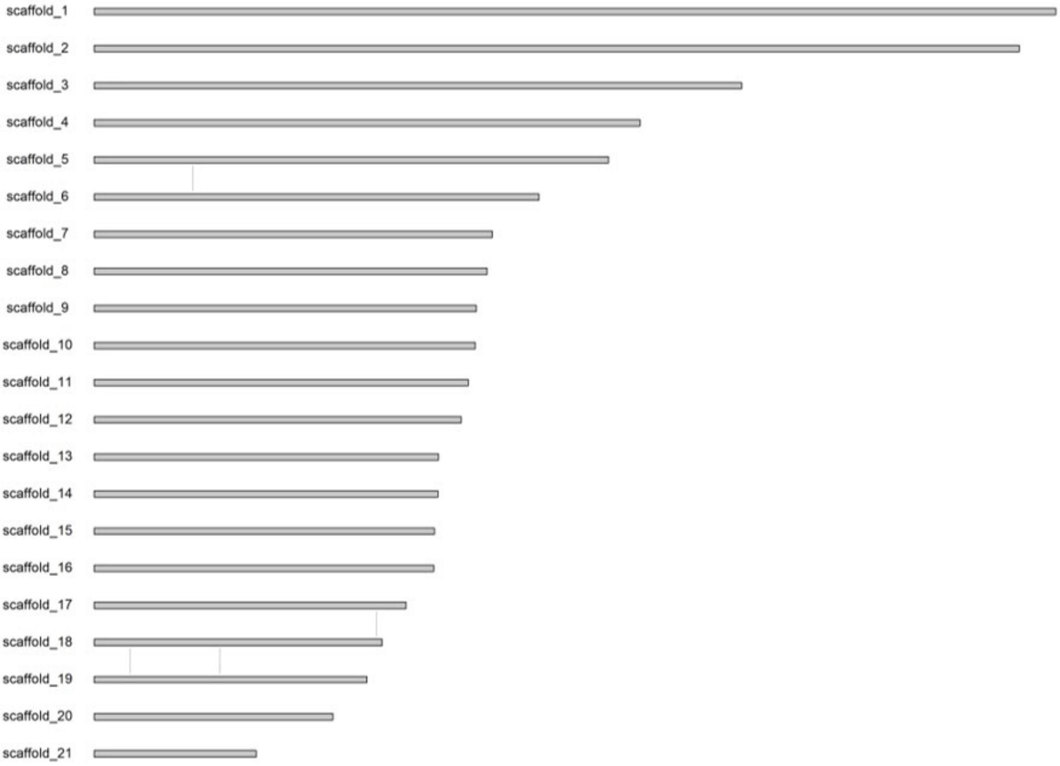


**Figure S4.11.** RIdeogram of the 21 chromosome-length scaffolds of *Pristina leidyi* showing the genomic distribution of Satellite repeats (1kb windows).

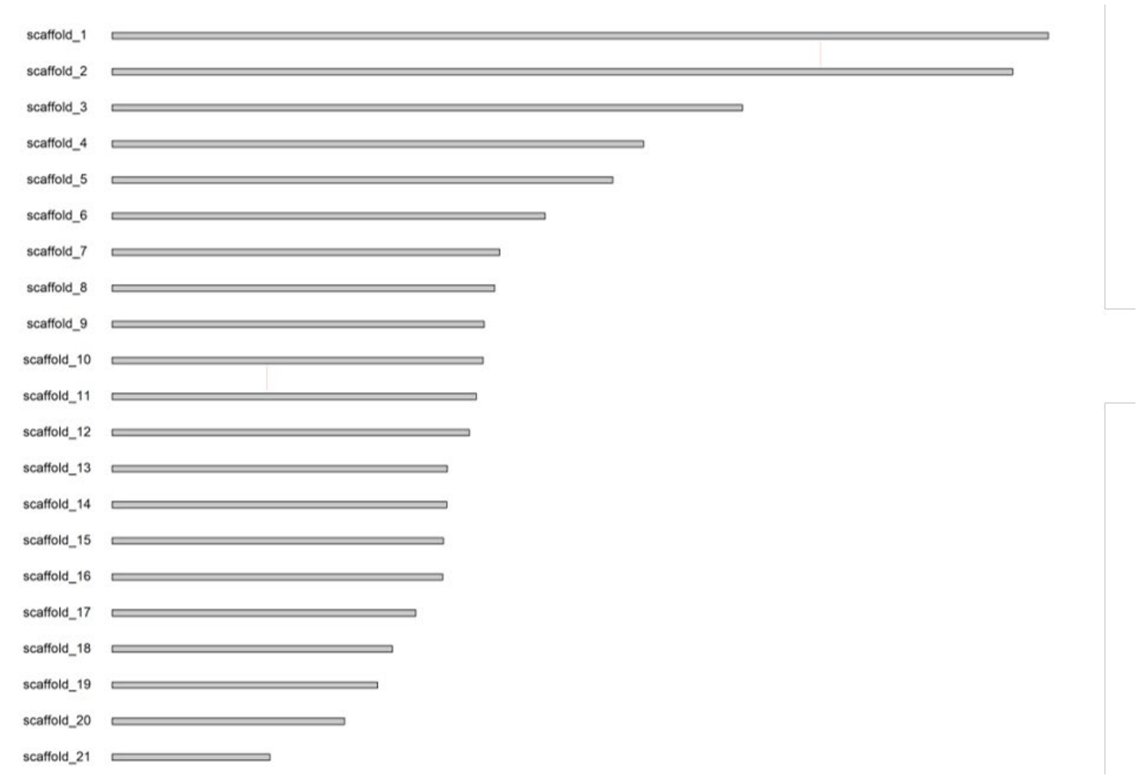


**Figure S4.12.** RIdeogram of the 21 chromosome-length scaffolds of *Pristina leidyi* showing the genomic distribution of PLE repeats (1kb windows).
