## Supplementary File 5_Functional annotation for "The annotated chromosome-level genome assembly of the water nymph worm *Pristina leidyi* (Annelida: Clitellata: Naididae), a model species for regeneration and asexual reproduction"

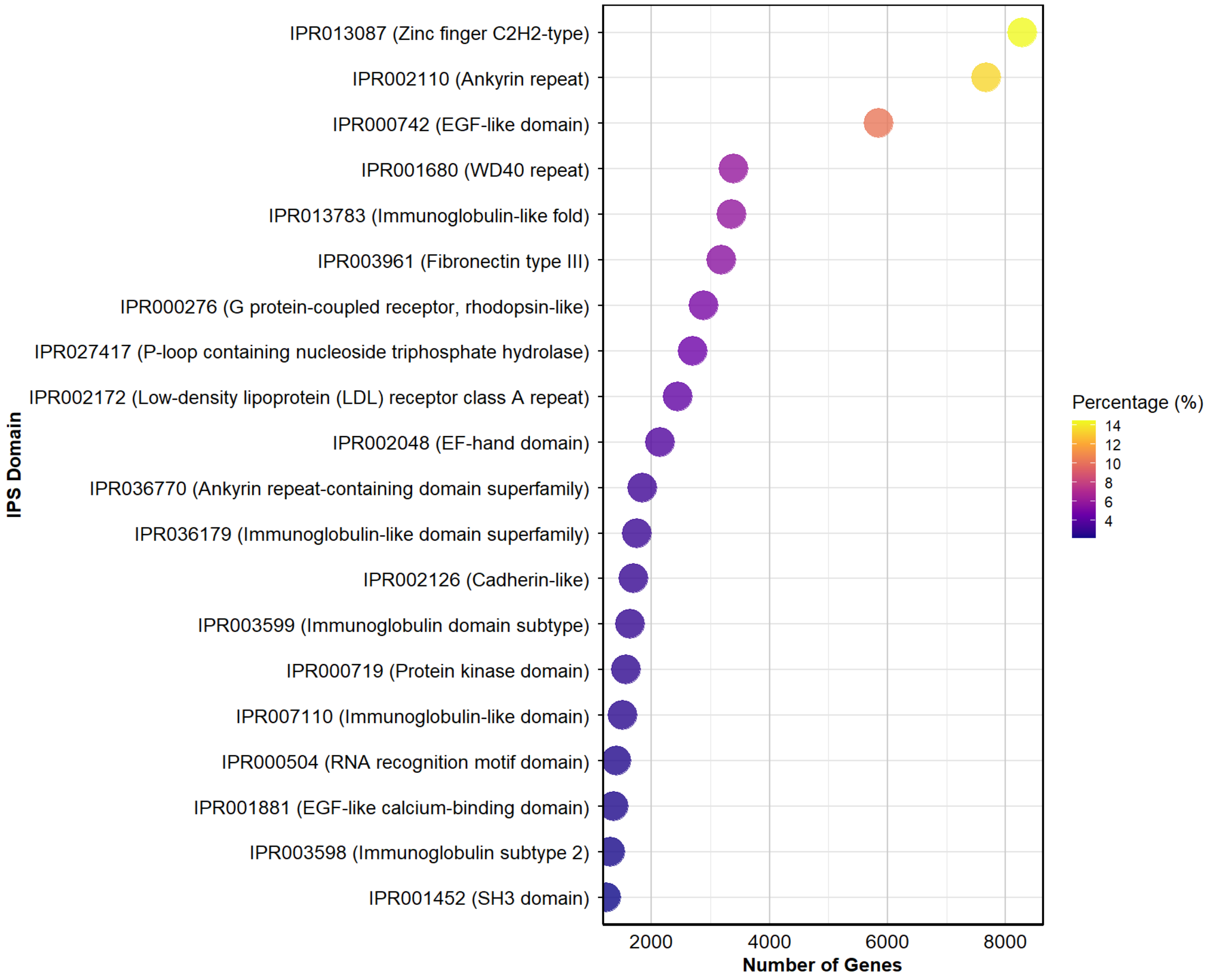



**Figure S5.1.** Top InterPro domain annotations in the *Pristina leidyi* genome. The figure shows the most abundant domains, with the number of genes and percentage of total annotated genes per domain.

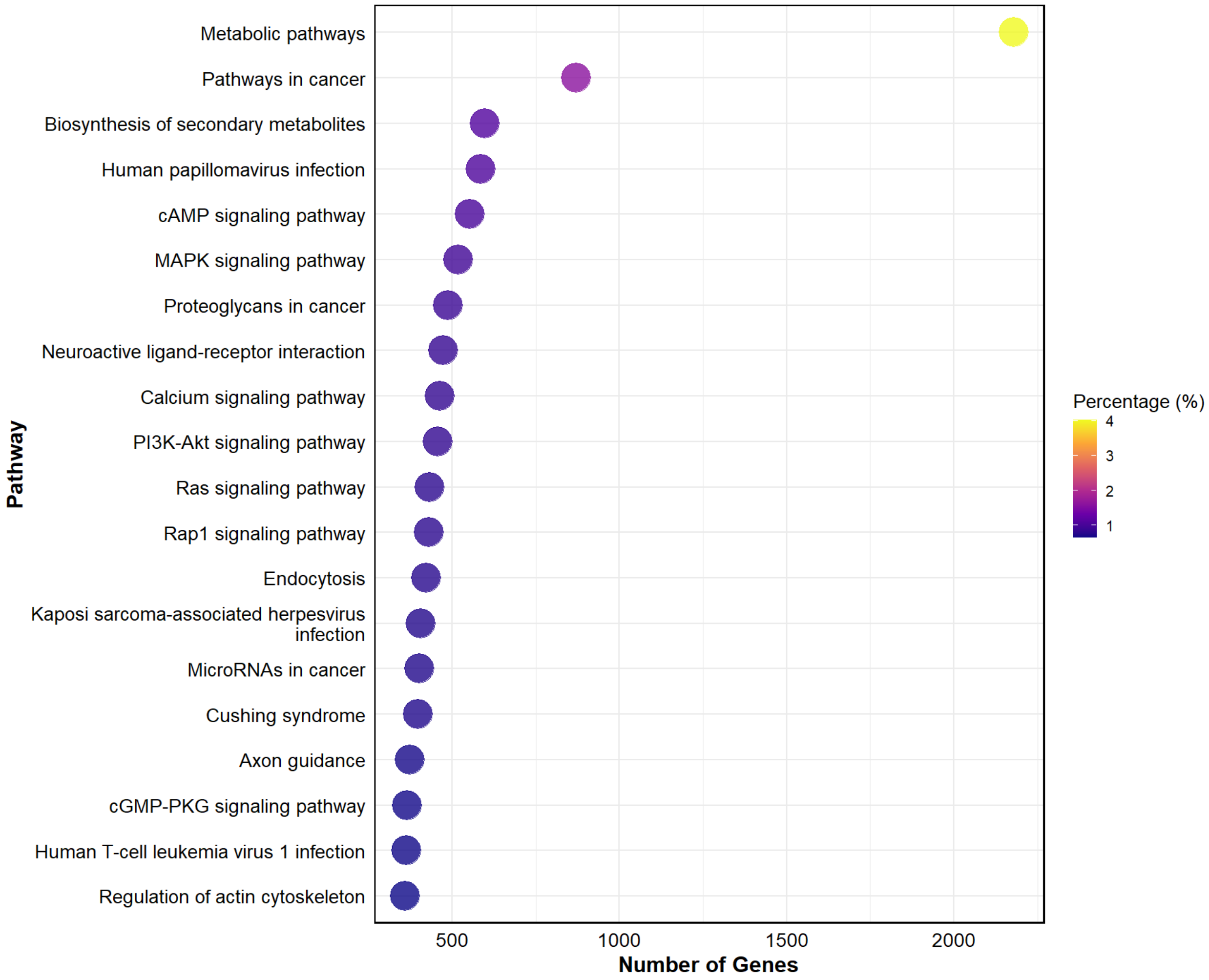


**Figure S5.2.** Top Kyoto Encyclopedia of Genes and Genomes (KEEG) in the *Pristina leidyi* genome. The figure shows the most abundant KEEG pathways, with the number of genes and percentage of total annotated genes per pathway.

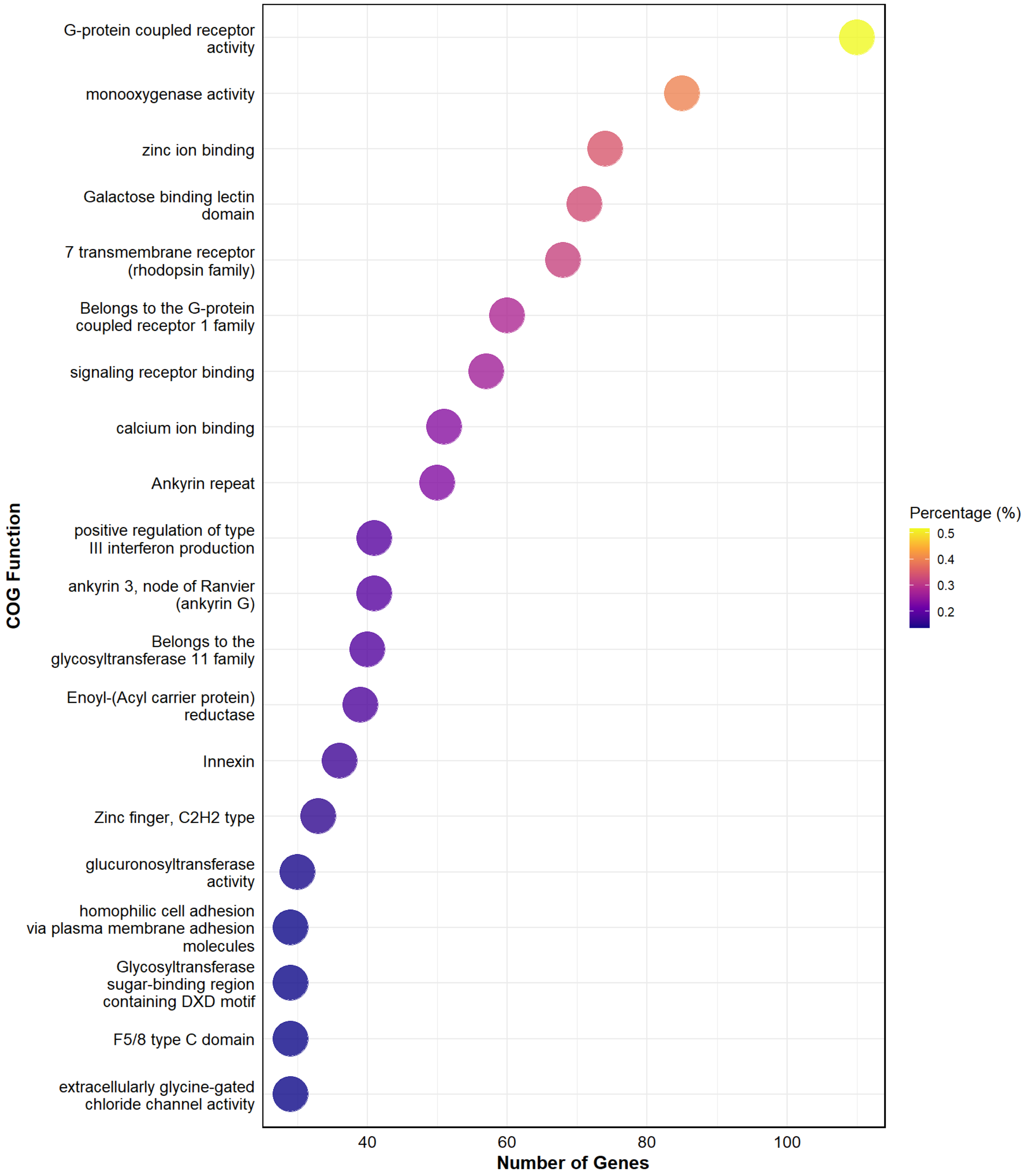


**Figure S5.3.** Top Clusters of Orthologous Groups (COG) in the *Pristina leidyi* genome. The figure shows the most abundant COGs, with the number of genes and percentage of total annotated genes per group.

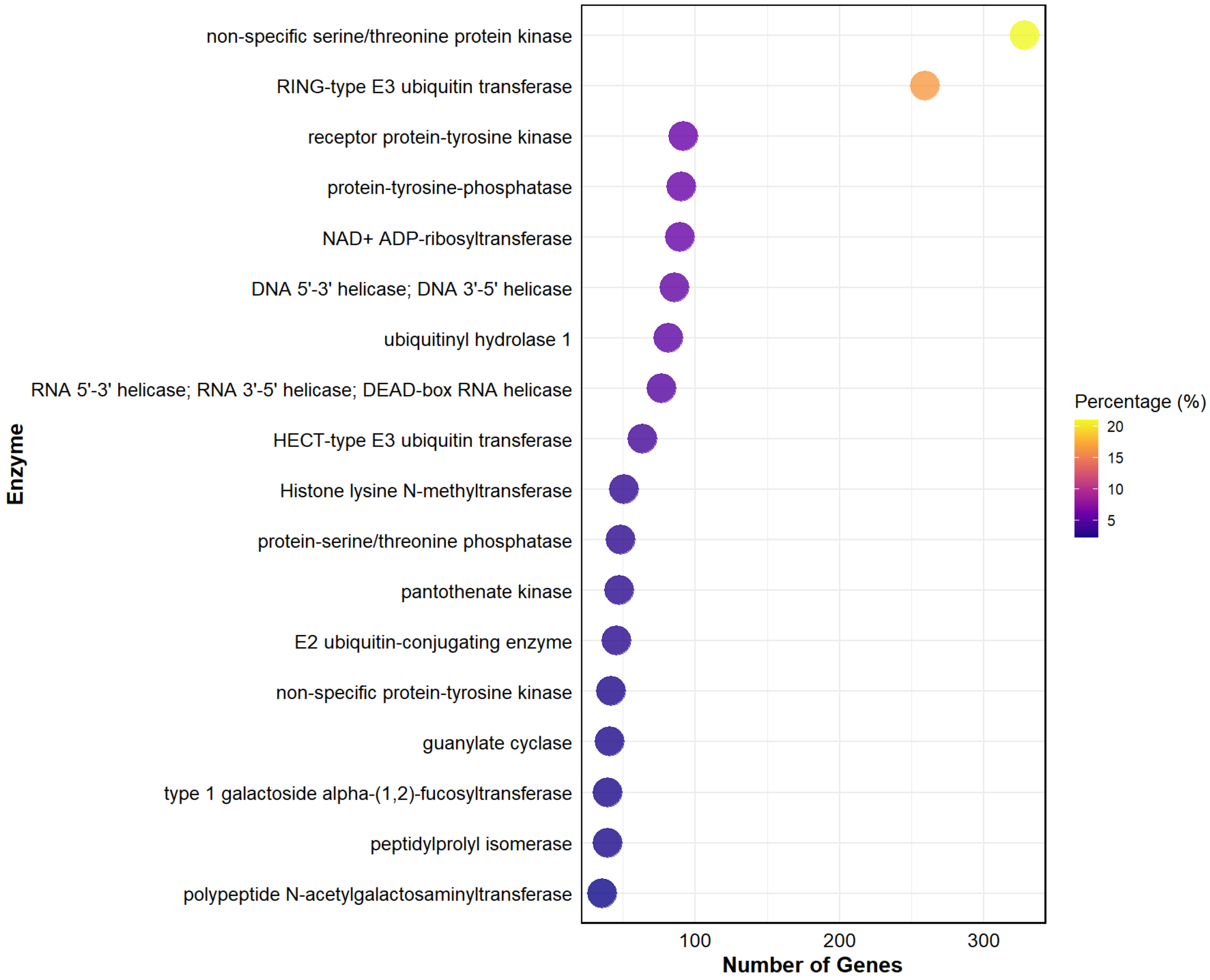


**Figure S5.4.** Top Enzyme Classes in the *Pristina leidyi* genome. The figure shows the most abundant enzymes, with the number of genes and percentage of total annotated genes per enzyme class.

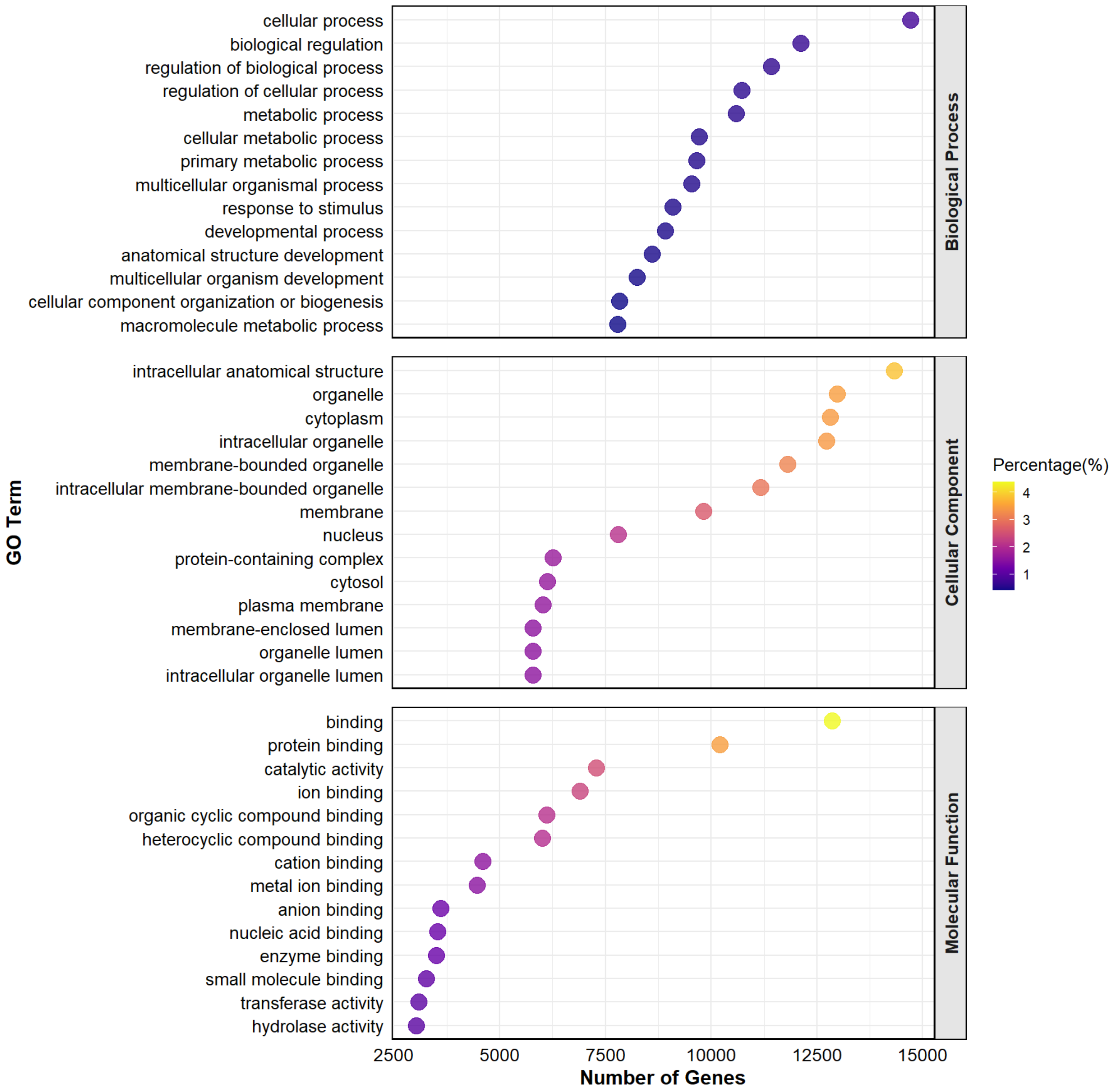


**Figure S5.5.** Top Gene Ontology (GO) terms per category in the *Pristina leidyi* genome, with the number of genes and percentage of total annotated genes per term.
